# CentiGraph: a cell-centric graph Transformer for self-supervised single-cell representation learning in spatial proteomics

**DOI:** 10.64898/2026.12.10.773108

**Authors:** Sanghyun Lee, Seungho Han, Kwangsoo Kim

## Abstract

Spatial proteomics foundation models such as KRONOS learn from image patches and obtain single-cell embeddings only after training. We present CentiGraph, a self-supervised model in which cells are tokens and each training example is a cell-centred subgraph of a spatial 8-nearest-neighbour graph. Tokens combine per-sample standardised intensities over a shared 199-marker vocabulary with measurement indicators, relative geometry and frozen image features. The evaluated embedding comes from a masked-reconstruction encoder that predicts the focal cell’s hidden markers from the cell and its 1-hop neighbours; a DINO objective aligning 1-hop and 4-hop graph views is trained jointly on the shared backbone. We pretrain on 204,021,172 cells from 18 fluorescence sources without imaging mass cytometry (IMC) and apply the model without fitting to 9 held-out spora-bench cohorts (182,842 test cells; 8 IMC). CentiGraph reaches a biological conservation score of 0.4585, against 0.4230 for measured marker intensities and 0.3362 for KRONOS. Training-free controls that append or average the markers of the same 8 neighbours do not reproduce this margin (at most 0.4158). In a linear cell-type probe with patient-grouped cross-validation, CentiGraph has the highest mean macro F1 (0.6006, against 0.5764 for the markers and 0.5760 for KRONOS) but is best in only 5 of 9 cohorts. The markers score higher on scGraph (0.8542 vs 0.8113).

## 1 Introduction

Multiplexed protein imaging measures tens of proteins in each cell of an intact tissue section. Platforms include co-detection by indexing (CODEX, now PhenoCycler), imaging mass cytometry (IMC), multiplexed ion beam imaging, cyclic immunofluorescence and multiplexed immunofluorescence (MxIF, Cell DIVE, IBEX) [1–3]. A typical analysis segments cells, quantifies marker intensities, assigns cell phenotypes and then characterises cellular neighbourhoods [4–6]. Single-cell phenotypes and their spatial arrangement are associated with clinical outcomes. In melanoma, the proximity of antigen-experienced cytotoxic T cells to tumour cells is associated with response to immune checkpoint inhibitors [7]. In non-small cell lung cancer, regulatory T cell interactions and cellular neighbourhoods are associated with response to PD-1 axis immunotherapy [8]. In ductal carcinoma in situ, the structure and composition of the stroma are associated with later invasive recurrence [9]. In follicular lymphoma, tissue architecture and stromal features are enriched in patients who relapse early [10]. Fibroblast–myeloid niches in tumour-colonised lymph nodes are linked to T cell dysfunction [11], and the spatial organisation of IDH-mutant glioma changes with histological grade [12]. These analyses depend on single-cell representations of cell identity, and many of them also use the cell’s tissue context.

Foundation models pretrained without labels on large corpora are now used to produce such representations. In single-cell transcriptomics they are an established approach [13–15], and some proposals extend them to models of cells within tissues [16]. Spatial proteomics foundation models have followed. KRONOS is pretrained with self-supervision on more than 47 million image patches covering 175 protein markers, 16 tissue types and 8 fluorescence imaging platforms [17]. VirTues learns representations of proteins, cells, niches and tissues from multiplex images [18]. Both models learn from image patches. Single cells enter KRONOS only after pretraining, when the trained image encoder is applied to segmented cells. Relations between cells, such as adjacency, neighbourhood graphs and tissue topology, are not modelled as such during representation learning.

Learned image-only cell embeddings do not necessarily improve on the quantified marker intensities. On the 9 held-out cohorts of the spora-bench cell-probe benchmark [19], KRONOS cell embeddings have a biological conservation score of 0.3362, against 0.4230 for the measured markers (Section 4.1). A separate evaluation also reports that mean marker intensities exceed KRONOS embeddings in cross-cohort cell-type transfer [18]. Because KRONOS receives images only, the measured markers, not KRONOS, are the reference against which a learned representation that receives the markers as input must be judged.

We present CentiGraph (CEll-ceNTrIc GRAPH; Fig. 1), a self-supervised graph Transformer that uses the cell as its training unit. Each cell is a token, and each training example is a subgraph of a spatial *k*-nearest-neighbour graph (*k* = 8) centred on one cell. Each token carries the cell’s marker intensities over a shared vocabulary of 199 markers with binary measurement indicators, its position relative to the focal cell, and a frozen image feature. Attention covers all token pairs in a view and receives a learned additive bias computed from pairwise geometry and *k*-nearest-neighbour adjacency. The cell embedding used at inference is trained by masked reconstruction of the focal cell’s markers, with the neighbours’ markers visible. A DINO self-distillation objective [20] is trained on the same backbone through a separate context head; it aligns a local view of the focal cell and its 1-hop neighbours with a global view of the cells within 4 hops, so that views are defined by graph hops rather than image crops. We pretrain CentiGraph on 204,021,172 cells from 598 samples and 18 fluorescence sources [8, 10–12], none of them IMC, and evaluate it without fitting on 8 IMC cohorts and 1 CODEX cohort.

**Figure 1:**
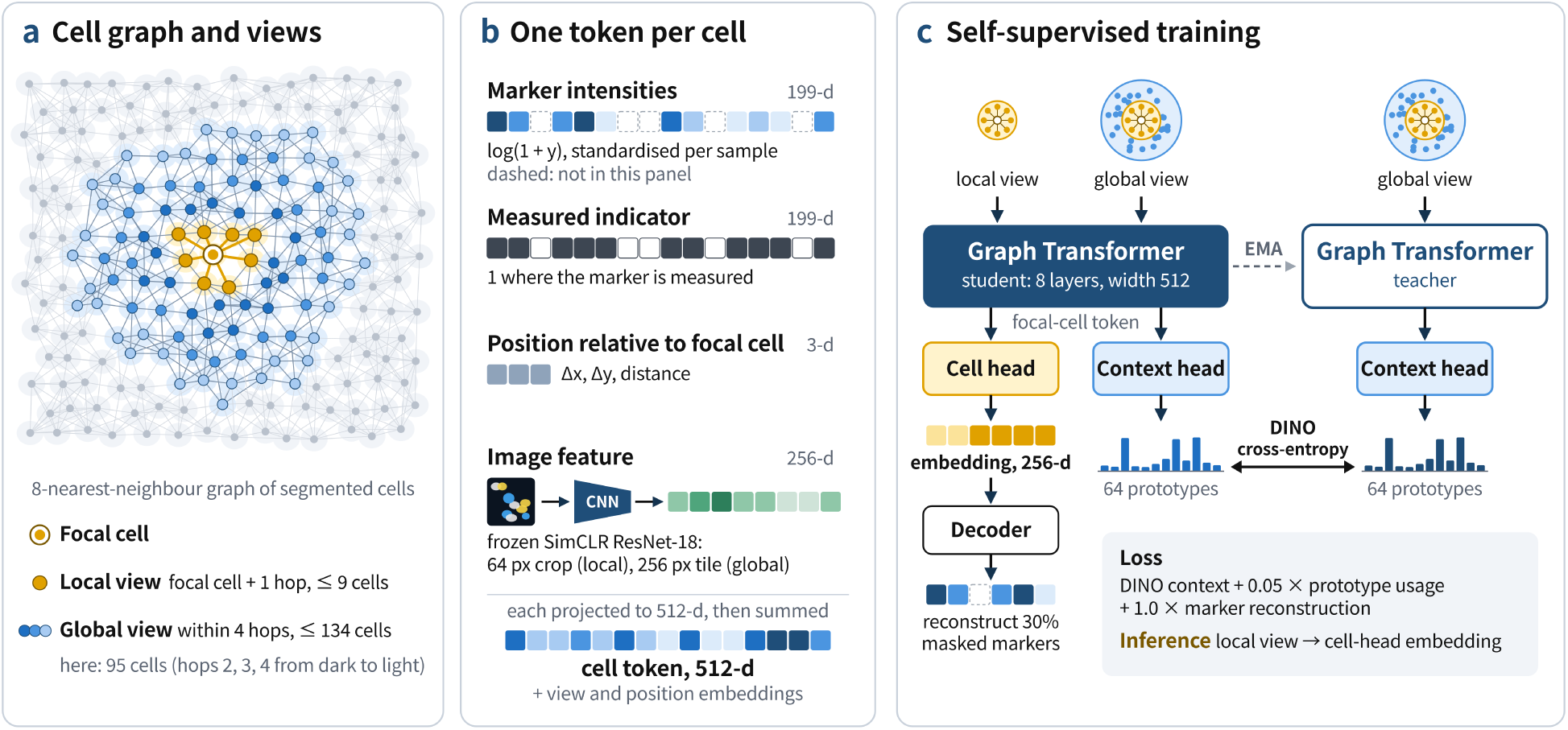
Overview of CentiGraph. **a**, Segmented cells of a sample form a spatial 8-nearest-neighbour graph (simulated cell field). For a focal cell, the local view is the cell and its 1-hop neighbours (at most 9 cells) and the global view is the cells within 4 hops (at most 134 cells; 95 in this example). **b**, Each cell is one token: standardised marker intensities over the 199-marker vocabulary (markers outside the sample’s panel are empty), a measurement indicator, the position relative to the focal cell and a frozen SimCLR ResNet-18 image feature, each projected to 512 dimensions and summed with view and position embeddings. **c**, Training. The student graph Transformer receives both views and the teacher, an exponential moving average (EMA) of the student, the global view. Context heads assign the focal-cell token to 64 prototypes and are trained with the DINO cross-entropy; the cell head gives the 256-dimensional embedding, from which a decoder reconstructs the focal cell’s masked markers. At inference only the unaugmented local view and the cell head are used.

Our contributions are:

- A pretraining scheme for spatial proteomics whose training unit is a cell-centred subgraph. Marker intensities and image features are joint token inputs over a shared marker vocabulary with measurement indicators, so that cohorts with different panels are pooled in one model; adjacency enters as an attention bias; and self-distillation views are nested graph-hop neighbourhoods.
- An evaluation on 9 held-out spora-bench cohorts, 8 of them on a platform (IMC) absent from pretraining, in which all representations are scored on the same cells and the measured markers serve as the reference without learning. CentiGraph exceeds the markers on biological conservation (0.4585 vs 0.4230) and on cell-type silhouette in 8 of 9 cohorts, and is below them on scGraph. Full per-cohort results are reported.
- Training-free neighbour controls on the same 8-nearest-neighbour graph and a linear cell-type probe under patient-grouped cross-validation, which test whether the margin over the markers follows from neighbour aggregation or from the label-tuned clustering behind ARI and NMI.
- A correction of the background-masking step of spora-bench’s KRONOS wrapper, which overwrote the source image in place and lowered KRONOS’s biological conservation score from 0.3362 to 0.2276.
- A sensitivity analysis over DINO hyperparameters (number of prototypes, teacher temperature, EMA momentum) with 7 separately trained 20,000-step models, all of which exceed the markers on biological conservation.

## 2 Related Work

### 2.1 Foundation models for multiplexed protein imaging

Self-supervised models for multiplexed protein images mostly learn from image patches. CANVAS trains a vision transformer with masked image modelling directly on IMC images of lung tumours. It needs no cell segmentation, and its unit of analysis is the local micro-environment patch rather than the cell [21]. KRONOS builds on the DINOv2 student–teacher framework [22]. It is pretrained on more than 47 million patches from 8 fluorescence platforms and handles variable marker panels by encoding each marker channel separately [17]. Its pretraining operates on patches; cell-level embeddings are obtained afterwards from segmented cells, and cell phenotyping is done with probes on these embeddings [17]. VirTues applies masked autoencoding to marker-by-patch tokens and derives cell and niche representations from patch tokens using segmentation masks [18]. In contrast to these channel-mixing encoders, Gutwein et al. report that a small channel-independent model keeps marker-specific information better than early-fusion convolutional networks on a Hodgkin lymphoma CODEX dataset [23]. In all of these models, the cell is a region of an image, and adjacency between cells is not an explicit input. We use KRONOS as the learned baseline because spora-bench provides a wrapper for it; VirTues, CANVAS and channel-independent encoders are not compared here.

Two methods model relations between cells during learning. CellPLM treats cells as tokens and tissues as sentences, and uses spatially resolved transcriptomics to learn cell–cell relations during pretraining [24]. CellSNAP learns per-cell representations that combine marker expression, spatial neighbourhood information and local image crops, and is applied to CODEX and spatial transcriptomics datasets [25]. CellPLM is designed for transcriptomics. CellSNAP is fitted per dataset and is not pretrained across cohorts. CentiGraph shares the cell-as-token formulation with CellPLM and the fusion of expression, neighbourhood and image inputs with CellSNAP. It differs from both in its training setting: it is pretrained without labels across 18 fluorescence protein-imaging sources with a shared 199-marker vocabulary and measurement indicators, and then applied without fitting to held-out cohorts, including cohorts from another imaging platform.

### 2.2 Graph-based representation of cells and spatial niches

Cellular neighbourhoods are a standard unit of analysis in multiplexed imaging. They are usually defined by aggregating the phenotypes or marker profiles of each cell’s nearest spatial neighbours and clustering the resulting windows [3, 5, 6]. Studies of immunotherapy response and tumour progression rely on such neighbourhood and proximity analyses [7, 8, 11]. Computational problems in spatial omics span length scales, from individual cells to niches and whole tissues [6]. A representation therefore has to separate a cell’s own identity from the identity of its neighbourhood. Neighbourhood aggregation mixes the two by construction, because a cell’s representation becomes a function of its neighbours’ features. Graph neural network approaches to cell graphs are reviewed in [4]; many of these models are trained with labels or fitted to a single dataset [4, 25].

CentiGraph also makes a cell’s embedding a function of its neighbours: at inference the embedding is computed from the focal cell and its up to 8 graph neighbours. It differs from a fixed neighbourhood average in two respects. Every token in a view attends to every other token, with adjacency entering as one of 7 pairwise features in a learned attention bias, and the embedding is read from the focal-cell token and trained to reconstruct the focal cell’s own markers.

### 2.3 Self-supervised objectives and graph views

CentiGraph adapts prototype-based self-distillation. SwAV assigns features online to a set of prototypes and enforces consistent assignments across augmented views. It also introduced multi-crop augmentation from image crops at several resolutions [26]. DINO replaces the explicit assignment step with self-distillation from an exponential-moving-average teacher. It avoids collapse by centring and sharpening the teacher outputs, and trains the student to match global-crop teacher outputs from both local and global crops [20]. iBOT adds masked prediction of patch tokens with an online tokenizer [27]. DINOv2 combines the DINO and iBOT objectives at scale with additional regularisation [22]. In all of these methods, a view is an image crop, and crops of a tissue image do not correspond to cellular neighbourhoods.

Clustering-based objectives can degenerate when most samples are assigned to a few clusters. Regularised information maximisation adds a class-balance term to a discriminative clustering objective [28]. SeLa enforces an equipartition of pseudo-labels by solving an optimal transport problem with the Sinkhorn–Knopp algorithm [29], a step that SwAV also uses [26]. CentiGraph follows the class-balance idea with a batch-level entropy term on mean prototype usage, weighted at 0.05 (Section 3.5).

On graphs, Subg-Con contrasts a central node with a context subgraph sampled around it. It argues that sampling subgraphs avoids the bias of full-graph objectives towards either global or 1-hop structure, and reduces memory cost [30]. CentiGraph also trains on subgraphs centred on a node. It uses two nested subgraphs as the DINO view pair: the 1-hop local view, with at most 9 cells, and the 4-hop global view, with at most 134 cells.

### 2.4 Benchmarks and metrics for single-cell embeddings

Embedding quality is usually measured as biological conservation and batch mixing. Biological conservation scores how well clusters of the embedding recover annotated cell types, using the adjusted Rand index (ARI) [31], normalised mutual information (NMI) [32] and cell-type silhouette width. Batch mixing scores how well cells from different patients or slides mix, using batch silhouette width, iLISI and kBET. These metrics carry known biases. ARI and NMI depend on the clustering resolution. Batch metrics are unreliable when a cohort has few patients. Reference-based metrics favour representations close to their reference. Wu et al. benchmarked six single-cell foundation models against established baselines with 12 metrics, including the ontology-informed scGraph-OntoRWR. They found that no foundation model led across all tasks and that simpler models adapted more efficiently to specific datasets [33]. We therefore report every metric for every representation on the same cells and include the measured markers as a reference without learning.

## 3 Methods

Figure 1 summarises the model: the cell graph and its two views (Section 3.1), the cell token (Section 3.2) and the shared graph Transformer with its heads (Sections 3.3 to 3.5).

### 3.1 Cell graph and Global-Local views

A tissue sample *s* is a set of segmented cells V*_s_*, each with a centroid **c***_i_* ∈ R^2^. For every sample we build a spatial *k*-nearest-neighbour graph *G_s_* = (V*_s_, E_s_*) with *k* = 8, in which (*i, j*) ∈ E*_s_* if *j* is one of the 8 cells closest to *i* in Euclidean distance between centroids. For a focal cell *i* we define two views. The local view N_1_(*i*) contains *i* and its 1-hop neighbours, at most 9 cells. The global view N_4_(*i*) contains all cells reached from *i* within 4 hops by breadth-first search (BFS), capped at 134 cells. Both views contain the focal cell, and N_1_(*i*) ⊆ N_4_(*i*) whenever the cap is not reached.

The cap was set from the measured size of the 4-hop neighbourhood on 57,600 sampled centres (Fig. 2, Appendix A.2). The mean cumulative number of cells within *h* hops is 9.0, 24.56, 48.80 and 81.93 for *h* = 1, …, 4. At 4 hops the median is 85 cells, the 5th percentile 52, the 95th percentile 103, the 99th percentile 112 and the maximum 164. A fraction of 0.000278 of centres exceed the cap of 134 cells, and the cap keeps a fraction of 0.99998 of all 4-hop cells. Because neighbourhoods in a spatial *k*-nearest-neighbour graph overlap strongly, the 4-hop view is far smaller than the bound of 4,681 cells for a tree with branching factor 8.

**Figure 2:**
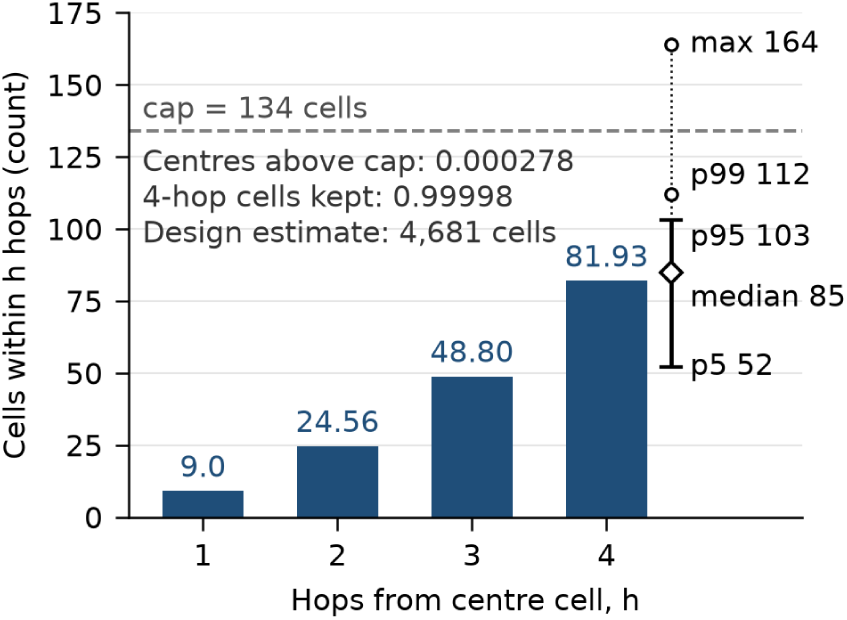
Size of the global view on the *k* = 8 cell graph over 57,600 sampled centres. Bars give the mean cumulative number of cells within *h* hops (9.0, 24.56, 48.80, 81.93 for *h* = 1–4). The marker on the right gives the 4-hop 5th percentile (52), median (85), 95th percentile (103), 99th percentile (112) and maximum (164); the dashed line is the 134-cell cap. A fraction of 0.000278 of centres exceed the cap, which keeps 0.99998 of 4-hop cells. A tree with branching factor 8 would give 4,681 cells within 4 hops.

### 3.2 Node features and tokenisation

#### Marker features

Marker channels from all sources are harmonised into a shared vocabulary of *M* = 199 markers. For cell *j* in sample *s* with raw intensity *y_jm_* for marker *m*, the input is

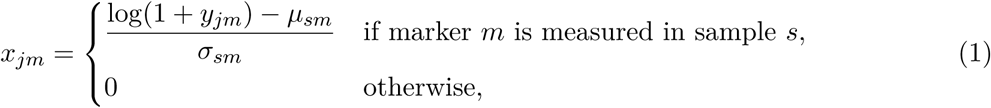

where *µ_sm_* and *σ_sm_* are the mean and standard deviation of log(1 + *y_jm_*) over the cells of sample *s*. A binary measurement indicator *o_jm_* ∈ {0, 1} records whether marker *m* is measured, giving **x***_j_* ∈ R^199^ and **o***_j_* ∈ {0, 1}^199^. Markers of a panel that are absent from the vocabulary do not enter the model. Per-sample standardisation removes sample-level shifts in each marker’s mean and scale before the model sees the data.

#### Geometry

Each token carries its position relative to the focal cell *i*, **r***_ij_* = (Δ*x_ij_,* Δ*y_ij_,* ‖**c***_j_* − **c***_i_*‖), with (Δ*x_ij_,* Δ*y_ij_*) = **c***_j_* − **c***_i_*.

#### Image feature

A ResNet-18 [34] with 199 input channels is pretrained with SimCLR [35] for 200,000 steps on 1 H200 GPU (about 4.7 h) on the fluorescence corpus and then frozen. It produces a 256-dimensional feature **f***_j_*^(*v*)^ that depends on the view *v*. In the local view the input is a 64 px crop centred on the cell. In the global view it is the 256 px grid tile that contains the cell. Features are precomputed for every cell crop and every tile. Crop and tile sizes are defined in pixels: on IMC at 1.0 µm/px they cover 64 µm and 256 µm, and on the CODEX cohort at 0.377 µm/px about 24 µm and 97 µm. The image encoder saw no IMC images during its pretraining, so on the IMC test cohorts the image features are applied outside their training domain.

#### Tokens

Each input is linearly projected to width *d* = 512 and the projections are summed. A learned view embedding **u***_v_* (*v* ∈ {L, G} for local and global) and a token-position embedding **p***_π_*_(_*_j_*_)_, where *π*(*j*) is the position of cell *j* in the token sequence, are added before layer normalisation:

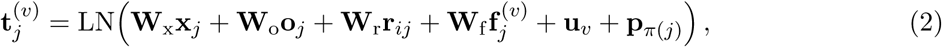

with **W**_x_, **W**_o_ ∈ R^512×199^, **W**_r_ ∈ R^512×3^ and **W**_f_ ∈ R^512×256^. Because of **p***_π_*_(_*_j_*_)_, the output can depend on the order in which the neighbour tokens are presented, in addition to their relative geometry **r***_ij_*. An additional cell-type-composition input was tested in earlier experiments and dropped because it gave no gain; the numbers from those experiments were not retained.

### 3.3 Graph Transformer with geometric attention bias

The backbone is a stack of 8 pre-norm Transformer layers [36] with width 512, 8 heads (head dimension *d_h_* = 64), feed-forward width 2048 and no dropout. Attention covers all token pairs in a view. In layer *l* and head *h*, the attention weight from token *j* to token *k* is

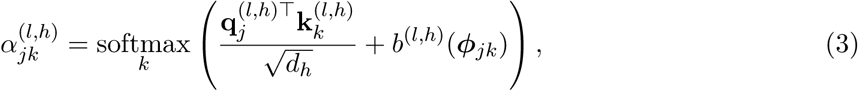

where *b*^(^*^l,h^*^)^ is a scalar bias for each layer and head. The biases are produced by an MLP with hidden width 64 from 7 pairwise features ***ϕ****_jk_* ∈ R^7^: the log of the normalised distance between *j* and *k*, the normalised displacement (2 components), the unit direction (2 components), a *k*-nearest-neighbour adjacency indicator and an identity indicator (*j* = *k*). Distances are normalised by the largest *k*-nearest-neighbour edge distance in the view, which makes the bias features independent of pixel size and cell density. Adjacency enters as a bias feature rather than as an attention mask, so a token can attend to any cell in the view and the model learns how strongly graph adjacency and distance modulate attention.

### 3.4 Readout heads and gradient paths

The readout **h***_A_* ∈ R^512^ is the output token of the focal cell after the final layer normalisation. Three heads read from it.

- The cell head *g*_cell_ is an MLP 512 → 512 → 256 that gives the cell embedding **e** = *g*_cell_(**h***_A_*) ∈ R^256^. This embedding is the inference output.
- The context head *g*_ctx_ is an MLP that gives a 256-dimensional context embedding **z** = *g*_ctx_(**h***_A_*). With *K* = 64 learnable prototypes **w**_1_, …, **w***_K_*, each L2-normalised, the context logits are the cosine similarities *s_k_* = **z**^T^**w***_k_/*‖**z**‖.
- The decoder *g*_dec_ is an MLP 256 → 512 → 199 that reconstructs the focal cell’s 199 marker values from the cell embedding, **x̂** = *g*_dec_(**e**).

#### Gradient paths

The cell head and the decoder receive gradients only from the reconstruction loss L_cell_ (Section 3.5). The context loss and the usage loss act on the context head, the prototypes and, through **h***_A_*, the shared backbone. The evaluated embedding **e** is therefore the bottleneck of a masked-reconstruction path that sees the focal cell and its neighbours, and the DINO objective influences **e** only through the backbone. The context embedding **z** and the global view are used only during training.

### 3.5 Self-supervised objective

The training loss is

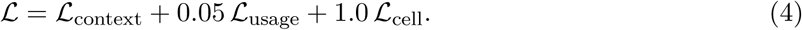

#### Context loss

The teacher network receives the global view and the student network receives both the local and the global view. Let **s***_t_* ∈ R*^K^* be the teacher context logits and **s**_*s*_^(*v*)^ the student logits for view *v*. Following DINO [20], the teacher distribution is centred and sharpened and the student distribution is tempered:

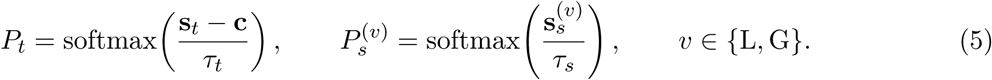

The context loss is the cross-entropy between teacher and student, summed over the two student views and averaged over the batch B of focal cells:

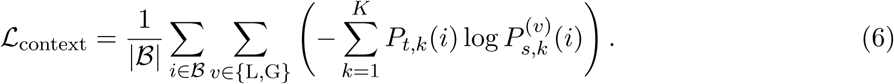

The student temperature is *τ_s_* = 0.1. The teacher temperature *τ_t_* rises linearly from 0.04 to 0.07 over the first 20,000 steps. The centre **c** is updated after each step as 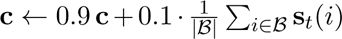.

#### Prototype-usage loss

For each student view, the batch-mean prototype distribution is computed from the untempered student logits, 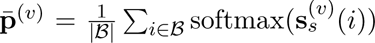. The usage loss is its negative entropy, averaged over the two views:

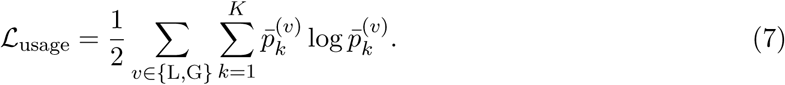

Minimising L_usage_ maximises the entropy of mean prototype usage within a batch, as in class-balance terms for discriminative clustering [28]. Because the cosine logits lie in [−1, 1], the untempered softmax over *K* = 64 prototypes is close to uniform for every cell, so the entropy of **p̄**^(*v*)^ stays close to its maximum even when the tempered assignments used by L_context_ concentrate on a few prototypes. The term therefore constrains the tempered assignments only weakly. An entropy on the tempered distribution, or Sinkhorn–Knopp equipartition [26, 29], would act on those assignments directly. We report the model as trained: the usage term acts on the context head and prototypes, and reaches the evaluated embedding **e** only through the shared backbone (Section 3.4).

#### Marker reconstruction loss

The reconstruction input is a separately augmented local view of the focal cell in which 30% of the focal cell’s markers are additionally hidden; the neighbours’ markers remain visible. With **x̂***_i_* the decoder output and **x***_i_* the measured markers, the loss is the squared error over measured entries only:

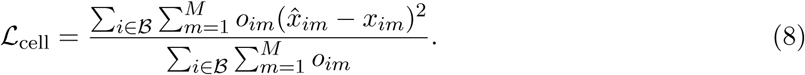

Because the neighbours’ markers are visible while part of the focal cell’s markers are hidden, this objective rewards predicting the focal cell partly from its neighbourhood.

#### Teacher update

The teacher parameters *θ_t_* are an exponential moving average of the student parameters *θ_s_*, *θ_t_←λ θ_t_* +(1-*λ*) *θ_s_*. The momentum *λ* rises from 0.996 to 1.0 on a cosine schedule over training.

### 3.6 Augmentation, sampling, optimisation and inference

The augmentations are coordinate jitter (standard deviation 0.01 of the min–max normalised coordinates), random rotation, marker dropout with probability 10% per entry and image-feature dropout with probability 10% per cell. Focal cells are drawn with replacement, and each of the 18 data sources receives equal probability mass, so large sources do not dominate training. Cells of the smallest sources, such as IBEX skin with 2,942 cells, are therefore revisited far more often than cells of the largest sources; augmentation and the varying neighbourhood context are the only sources of variation between these visits. We optimise with fused AdamW [37] at learning rate 2 × 10^−4^ and weight decay 10^−4^, with 2,000 linear warm-up steps followed by cosine decay. The global batch is 2,048 focal cells (512 per GPU). Training runs for 311,312 steps on 4 H200 GPUs with distributed data parallelism (DDP) and takes 18.0 h, with mean GPU utilisation of 93.9%. The 4-GPU throughput is 3.85 times that of 1 GPU. The random seed is 17.

We measure training length in centre subgraphs. One epoch is a fixed budget of 2,550,264 centre subgraphs, chosen to match the number of patches that a patch-based corpus of the same cell count would contain (the public KRONOS data have about 80 cells per patch: about 228 M cells in about 2,858,645 patches). The 250 epochs (311,312 steps of 2,048 centres) correspond to 638 M sampled centre subgraphs, 3.1 times the number of cells in the corpus. Compared with the 20,000-step models of Section 4.4, the long schedule leaves Bio similar (0.4585 vs 0.4377–0.4567), raises Batch (0.5439 vs 0.5197–0.5349) and lowers overlap@8 (0.0935 vs 0.1079–0.1135).

#### Inference

At inference, CentiGraph receives the unaugmented local view (the focal cell and its up to 8 graph neighbours) and outputs the 256-dimensional cell-head embedding **e**. The global view is not used at inference, so the tissue context available to the embedding is the 1-hop neighbourhood. Table 4 in the appendix lists all settings.

### 3.7 Pretraining corpus

The pretraining corpus contains 598 samples and 204,021,172 cells from 18 sources, all acquired on fluorescence platforms (CellDive, IBEX, MxIF, CODEX, CyCIF and other fluorescence cohorts distributed with spora); it contains no IMC data. The sources are NIH-NIAID CellDive and MxIF lymph node data, NIH-NIAID IBEX data from seven tissues [38, 39], UF CODEX spleen and thymus data from HuBMAP [40], and the train splits of seven spora [19] fluorescence cohorts [8, 11, 12, 41–44]. The NIH-NIAID CellDive and MxIF data are those of Radtke et al. [10]. Table 3 in the appendix lists samples and cells per source. Cells were segmented with Cellpose-SAM [45, 46] (Cellpose 4.2.1.1, 2048 px tiles), except where the provider’s curated masks were available. The corpus covers 89% of the cells in the public data released with KRONOS (about 2,858,645 patches and about 228 M cells); the ImmunoAtlas source was closed to new accounts and could not be included.

#### Separation from the evaluation data

Overlap with the evaluation data is excluded at the cohort level. Only the train splits of spora cohorts enter the corpus, and test-split tissues are excluded. None of the 9 evaluation cohorts is a corpus source: the 8 IMC cohorts are excluded because the corpus contains no IMC data, and the CODEX cohort phillips2021immune is not among the 18 sources (Table 3).

### 3.8 Evaluation protocol

#### Benchmark cohorts

We evaluate on the 9 cell-probe cohorts of spora-bench [19], using the test split only. Eight cohorts are IMC at 1.0 µm/px [7, 47–53], and the ninth, phillips2021immune [54], is CODEX at 0.377 µm/px. From each test image we sample min(400, ⌈50000/*n*_test images_⌉) random cells (132 per image for cords2024cancer), 182,842 cells in total. Cell-type labels come from the label column in each cohort’s configuration file, and the batch variable is the patient. Segmentation and marker quantification use spora’s instance masks. The cohorts cords2023cancer and phillips2021immune have 3 test patients each, so their batch scores are unreliable.

#### Compared representations

All representations are scored on the same cells.

- **CentiGraph**: the 250-epoch model with local-view inference (256 dimensions).
- **Measured markers**: the mean intensity of each marker channel in each cell, quantified from spora’s instance masks, transformed as log(1 + *y*) and z-scored per marker within each image over all segmented cells of the image. It uses the cohort’s full measured panel without nuclear stains and is not restricted to the 199-marker vocabulary. This representation involves no learning and contains no neighbour information.
- **Training-free neighbour controls**, built from the standardised markers **z***_i_* on the same 8-nearest-neighbour graph as CentiGraph, with neighbours taken among all segmented cells of the image: markers+mean8, the concatenation of **z***_i_* with the mean of its 8 nearest neighbours’ **z**, which is the marker information CentiGraph’s local view receives, without learning; markers+mean12, the same with 12 neighbours, in the style of BANKSY features [55]; and avg8, the mean of **z** over the cell and its 8 neighbours.
- **KRONOS** [17]: run through spora-bench’s KRONOS wrapper, unchanged except for one correction. The wrapper’s background-masking step overwrote the source image in place, which corrupted the input of every later cell from that image; the corrected wrapper masks a copy. The corrected wrapper is the KRONOS reference in all comparisons, and the uncorrected wrapper is reported in Appendix A.3.

#### Differences in input between representations

KRONOS embeddings are computed from images only. CentiGraph receives the focal cell’s markers, its neighbours’ markers and image features. The measured markers contain the focal cell’s quantified intensities only. Differences between CentiGraph and KRONOS therefore combine the effect of the marker input with the effect of learning, and the comparison with the measured markers is the test of whether the learned encoder adds to the quantified intensities. Two further differences bear on that comparison. Both representations are standardised per marker, CentiGraph’s input per sample (Eq. (1)) and the markers per image, so the two differ in the unit of standardisation, not in whether intensity shifts are removed. CentiGraph sees only the panel markers that map to the 199-marker vocabulary, whereas the markers representation is built from the measured panel; any marker outside the vocabulary is available only to the baseline, which favours the baseline, in particular on scGraph.

#### Metrics

We compute the scIB metrics [56] with scIB 1.1.7. Biological conservation (Bio) is the mean of ARI [31], NMI [32] and the cell-type average silhouette width (ASW), rescaled from *s* ∈ [−1, 1] to (*s* + 1)/2. Batch correction (Batch) is the mean of batch ASW, iLISI [57] and kBET [58] with the patient as batch. scGraph [59] is computed with scgraph-eval 0.1.2 as the mean of Rank-PCA, Corr-PCA and Corr-Weighted, with measured log marker expression as the reference. As a descriptive measure of how much spatial context an embedding carries, we report

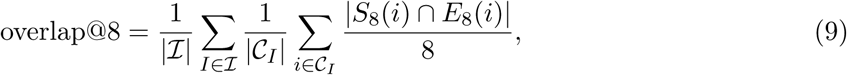

where I is the set of test images, C*_I_* the evaluated cells of image *I*, *S*_8_(*i*) and *E*_8_(*i*) the 8 nearest neighbours of cell *i* among C*_I_* in physical space and in embedding space. Cohort-level scores are averaged with equal weight over the 9 cohorts.

#### Interpretation of the metrics

(i) ARI and NMI compare Leiden [60] clusters with cell-type labels, and the Leiden resolution is chosen per representation to maximise NMI against the labels. The same rule is applied to every representation, so ARI and NMI report the best clustering agreement each representation reaches; cell-type ASW, the batch metrics, scGraph and overlap@8 do not depend on this choice. (ii) The cell-type labels are annotations from the original studies and may have been derived from marker expression, and scGraph uses marker expression as its reference; both favour the measured markers. (iii) With the patient as batch variable, batch differences include biological differences between patients, so higher batch mixing is not unconditionally preferable. (iv) overlap@8 is not a measure of cell-identity quality. For an encoder that receives each cell’s neighbours at inference, spatially adjacent cells share most of their input tokens, so part of a higher overlap@8 follows from construction.

#### Linear probe

To measure cell-type information without the label-tuned clustering, we fit a linear probe in each cohort on the evaluated cells common to all representations. Cross-validation is grouped by patient, with min(5, patients) folds, so no patient is in both the training and the test fold. Features are standardised on the training fold, and a multinomial logistic regression (L-BFGS, *C* = 1, at most 2,000 iterations) is fitted. Predictions are pooled over folds, and we report macro F1, weighted F1 and accuracy. The protocol was fixed before any probe result was seen. The probe is fitted on test-split patients only, because CentiGraph embeddings of the train split were not computed, so it differs from the probe protocol of spora-bench. The cohorts cords2023cancer and phillips2021immune have 3 test patients and therefore 3 folds.

#### Replication

We report one pretraining run (seed 17) and one evaluation per representation; no confidence intervals were computed. The 7 sweep models of Section 4.4 are separately trained runs that each change one DINO hyperparameter; they are not seed replicates of one configuration, so their spread combines run-to-run and hyperparameter variation. Agreement in sign across cohorts and sweep settings is the evidence of consistency we report.

**Figure 3:**
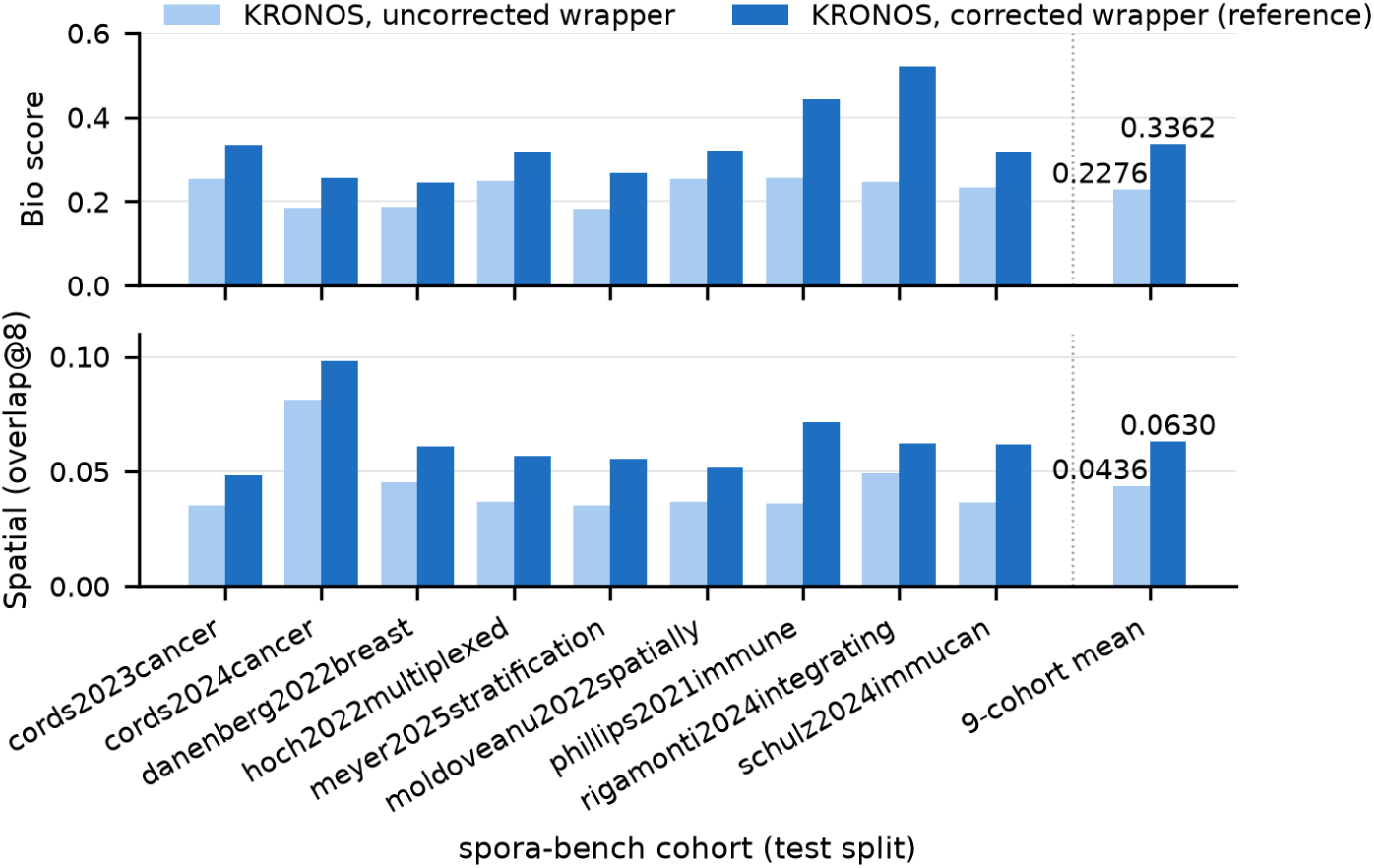
Effect of the KRONOS wrapper correction. Bio (top) and overlap@8 (bottom) for the uncorrected spora-bench KRONOS wrapper (light blue) and the corrected wrapper that masks a copy of the image (dark blue), per cohort and as the 9-cohort mean. The correction raises KRONOS in every cohort and lifts the mean from 0.2276 to 0.3362 on Bio and from 0.0436 to 0.0630 on overlap@8.

## 4 Results

### 4.1 Cell-type conservation and batch mixing on spora-bench

Table 1 and Fig. 4 give the 9-cohort means. CentiGraph has a Bio score of 0.4585, against 0.4230 for the measured markers and 0.3362 for KRONOS. It exceeds the markers on all three Bio components (ARI 0.4397 vs 0.3737, NMI 0.4015 vs 0.3674, ASW 0.5344 vs 0.5281). Against KRONOS, ARI rises from 0.2007 to 0.4397 and NMI from 0.3101 to 0.4015; because the measured markers already reach an ARI of 0.3737, most of this gap is attributable to the marker input.

**Figure 4:**
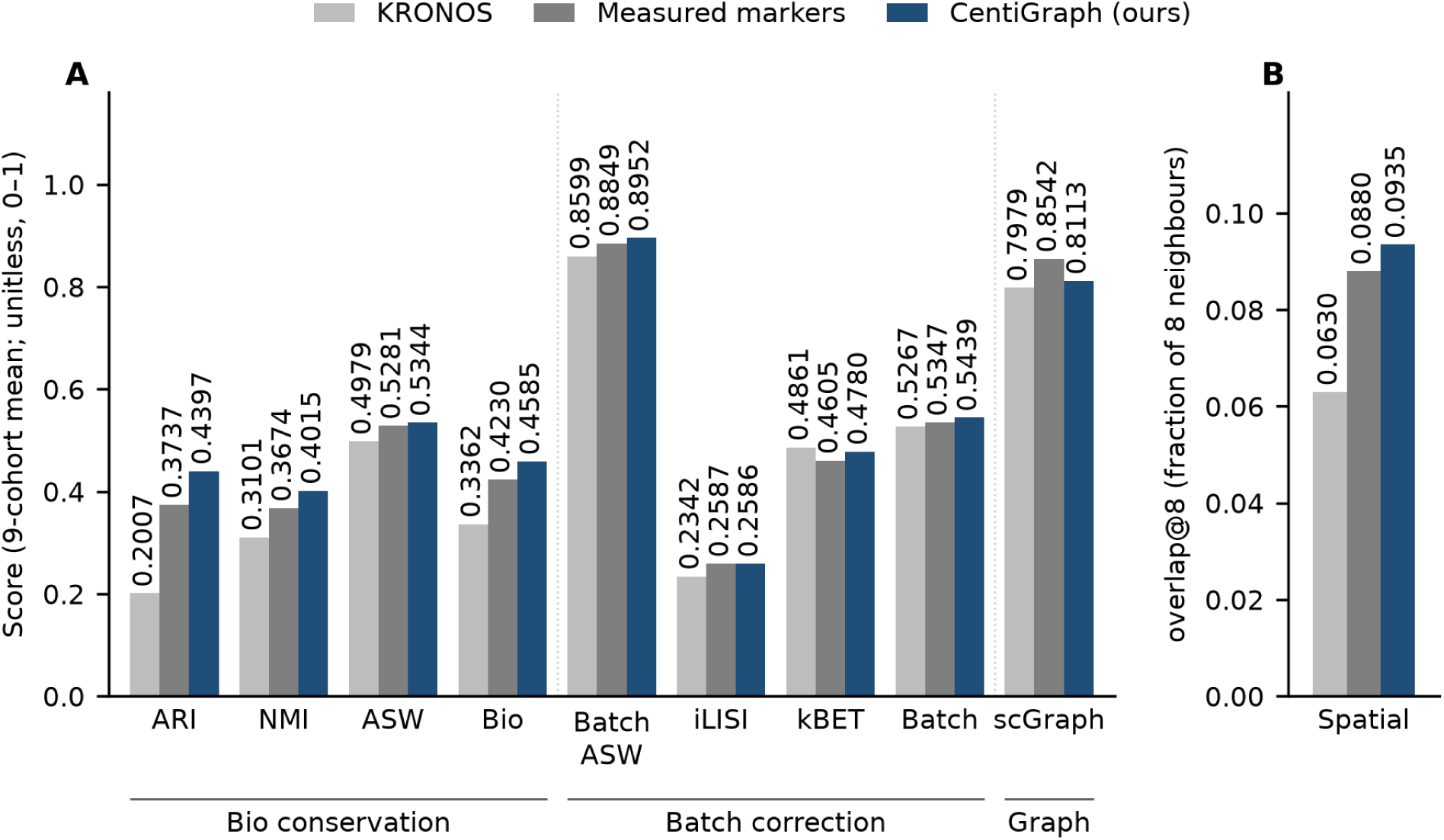
Means over the nine spora-bench test cohorts (182,842 cells; batch = patient). (A) scIB biological-conservation and batch-correction metrics and scGraph; (B) overlap@8, for KRONOS (corrected wrapper), measured log marker intensities and CentiGraph. The uncorrected KRONOS wrapper (Bio 0.2276, overlap@8 0.0436) is not shown. CentiGraph has the highest Bio (0.4585) and Batch (0.5439) but not the highest scGraph (markers 0.8542 vs 0.8113), kBET (KRONOS 0.4861 vs 0.4780) or iLISI (markers 0.2587 vs 0.2586).

**Table 1:** Means over the 9 spora-bench test cohorts (182,842 cells; batch = patient). KRONOS (image input only) is evaluated with the corrected wrapper; the uncorrected wrapper and per-cohort relative changes are reported in Tables 7 and 9. Bold marks the highest value per column. overlap@8 is descriptive and partly determined by construction for CentiGraph (Section 3.8).

|  | Biological conservation |  |  |  | Batch correction |  |  |  |  |  |
| Representation | ARI | NMI | ASW | Bio | BatchASW | iLISI | kBET | Batch | scGraph | overlap@8 |
|---|---|---|---|---|---|---|---|---|---|---|
| KRONOS | 0.2007 | 0.3101 | 0.4979 | 0.3362 | 0.8599 | 0.2342 | **0.4861** | 0.5267 | 0.7979 | 0.0630 |
| Measured markers | 0.3737 | 0.3674 | 0.5281 | 0.4230 | 0.8849 | **0.2587** | 0.4605 | 0.5347 | **0.8542** | 0.0880 |
| CentiGraph | **0.4397** | **0.4015** | **0.5344** | **0.4585** | **0.8952** | 0.2586 | 0.4780 | **0.5439** | 0.8113 | **0.0935** |

CentiGraph has a Batch score of 0.5439, against 0.5347 for the markers and 0.5267 for KRONOS. Its batch ASW (0.8952) is the highest of the three representations. Its kBET is 0.4780, below KRONOS (0.4861) and above the markers (0.4605), and its iLISI is 0.2586, against 0.2587 for the markers and 0.2342 for KRONOS. The Batch margin over the markers is not reproduced by the 20,000-step runs (Section 4.4).

CentiGraph’s scGraph score is 0.8113, above KRONOS (0.7979) and below the measured markers (0.8542), which are compared with themselves under this metric.

On overlap@8, CentiGraph has 0.0935, the markers 0.0880 and KRONOS 0.0630; for all representations, fewer than 1 of a cell’s 8 spatial neighbours is on average among its 8 embedding neighbours. The value for the markers, which contain no neighbour information, reflects spatial autocorrelation of cell types in tissue. The small margin of CentiGraph over the markers is consistent with its input including each cell’s neighbours.

### 4.2 Per-cohort analysis

Figure 5 compares Bio and overlap@8 of the three representations per cohort, and Fig. 6 shows the relative change of CentiGraph over KRONOS. The full per-cohort tables are in Appendix A.3.

**Figure 5:**
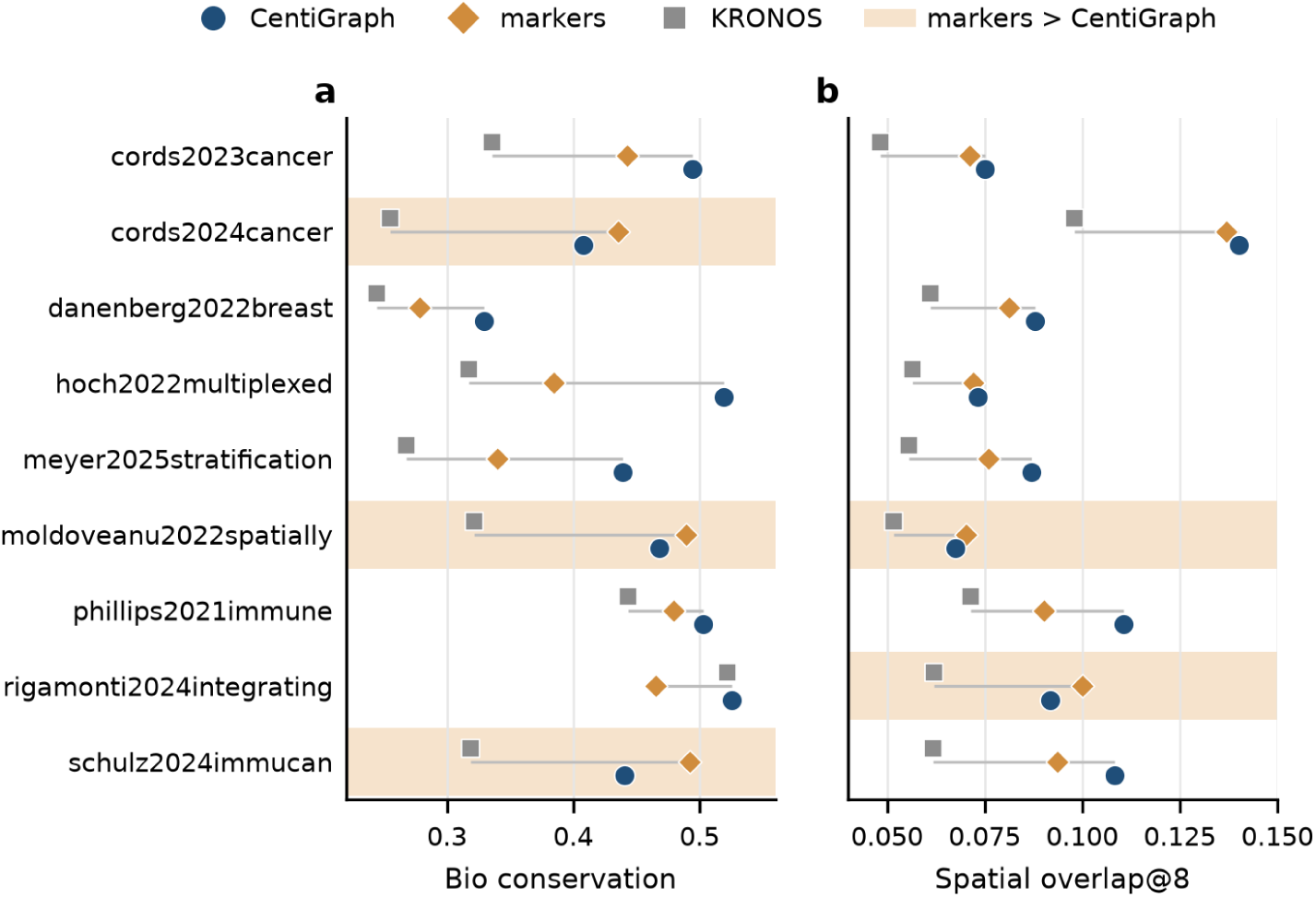
Per-cohort Bio (a) and overlap@8 (b) on the nine spora-bench test cohorts for KRONOS, measured markers and CentiGraph. Shaded rows mark cohorts where the markers score higher than CentiGraph: on Bio, cords2024cancer (0.4356 vs 0.4078), moldoveanu2022spatially (0.4892 vs 0.4684) and schulz2024immucan (0.4924 vs 0.4407); on overlap@8, moldoveanu2022spatially (0.0703 vs 0.0675) and rigamonti2024integrating (0.1001 vs 0.0918). CentiGraph has a higher overlap@8 than KRONOS in all nine cohorts.

**Figure 6:**
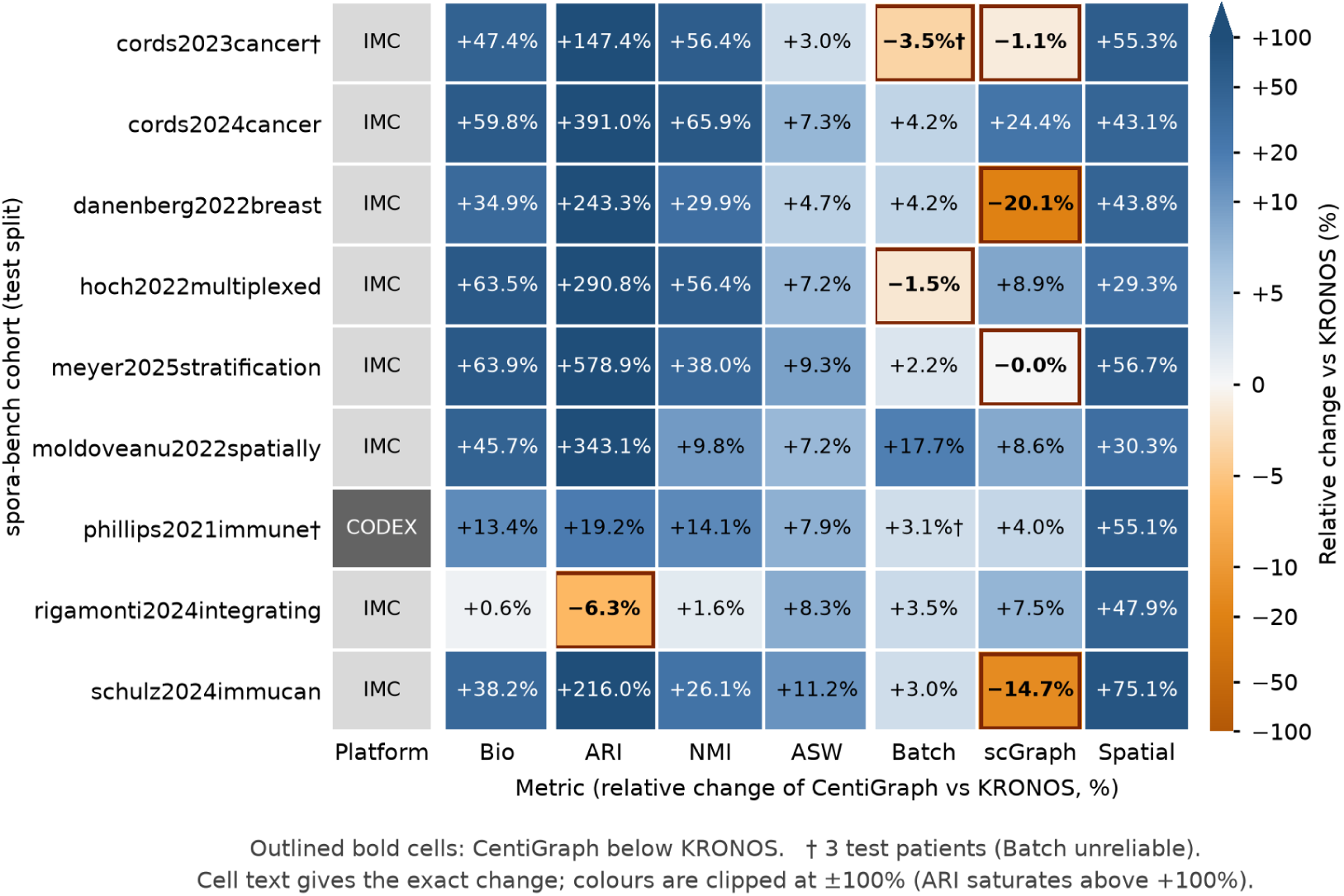
Per-cohort relative change of CentiGraph over KRONOS (CentiGraph / KRONOS − 1) on the nine spora-bench test cohorts; the platform column marks the CODEX cohort. The colour scale is centred at 0% and clipped at ±100% because ARI rises by up to +578.9% (meyer2025stratification); cell text gives the exact change. Outlined cells mark where CentiGraph scores below KRONOS, and † marks cohorts with 3 test patients, whose Batch scores are unreliable. CentiGraph is higher on overlap@8 (+29.3% to +75.1%) and Bio (+0.6% to +63.9%) in all nine cohorts, but lower on scGraph in four cohorts, by as much as −20.1% on danenberg2022breast. KRONOS receives images only, so these ratios include the effect of the marker input.

#### Where the margin over the markers comes from

CentiGraph’s Bio is higher than that of the markers in 6 of 9 cohorts. The markers are higher in cords2024cancer (0.4356 vs 0.4078), moldoveanu2022spatially (0.4892 vs 0.4684) and schulz2024immucan (0.4924 vs 0.4407), and these are also the three cohorts in which the markers have the higher ARI. Most of the mean Bio margin lies in ARI (0.4397 vs 0.3737) and NMI (0.4015 vs 0.3674), which are computed at the label-tuned

Leiden resolution. Cell-type ASW, which does not depend on the resolution, differs by 0.0063 in the mean (0.5344 vs 0.5281). This difference is small, but its sign is consistent: ASW is higher than that of the markers in 8 of 9 cohorts (the exception is moldoveanu2022spatially, 0.5582 vs 0.5625) and in all 7 sweep models (Section 4.4). No interval estimate is available for this difference (Section 3.8). The single CODEX cohort, phillips2021immune, follows the IMC pattern, with higher Bio (0.5028 vs 0.4798) and ASW (0.5273 vs 0.5248) than the markers.

#### Comparison with KRONOS

CentiGraph improves on KRONOS by at least 10% on Bio in 8 of 9 cohorts. The largest ratios, such as +578.9% on ARI in meyer2025stratification, occur where KRONOS has a very low ARI (0.0632); the markers reach 0.1723 in the same cohort. CentiGraph is below KRONOS on scGraph in four cohorts, including danenberg2022breast (0.5851 vs 0.7322) and schulz2024immucan (0.6856 vs 0.8034), and on ARI in rigamonti2024integrating (0.6016 vs 0.6420), the cohort in which KRONOS has its highest Bio (0.5220). On Batch, CentiGraph is lower than KRONOS in cords2023cancer and hoch2022multiplexed.

### 4.3 Training-free neighbour controls and linear probe

CentiGraph’s embedding is computed from the focal cell and its up to 8 graph neighbours, so part of its margin over the focal-cell markers could follow from neighbour aggregation alone. Table 2 compares it with three training-free controls built on the same graph (Section 3.8). None of the controls reaches CentiGraph’s Bio (0.4158 for markers+mean8, 0.4079 for markers+mean12 and 0.2841 for avg8, against 0.4585), and all three are below the focal-cell markers (0.4230). Per cohort, CentiGraph’s Bio is higher than that of markers+mean8 and markers+mean12 in 7 of 9 cohorts, and higher than that of avg8 in all 9 (Table 11). The two cohorts in which the concatenation controls have the higher Bio, cords2024cancer and schulz2024immucan, are two of the three cohorts in which the focal-cell markers are also higher. Appending or averaging neighbour profiles therefore does not reproduce the Bio margin.

**Table 2:**
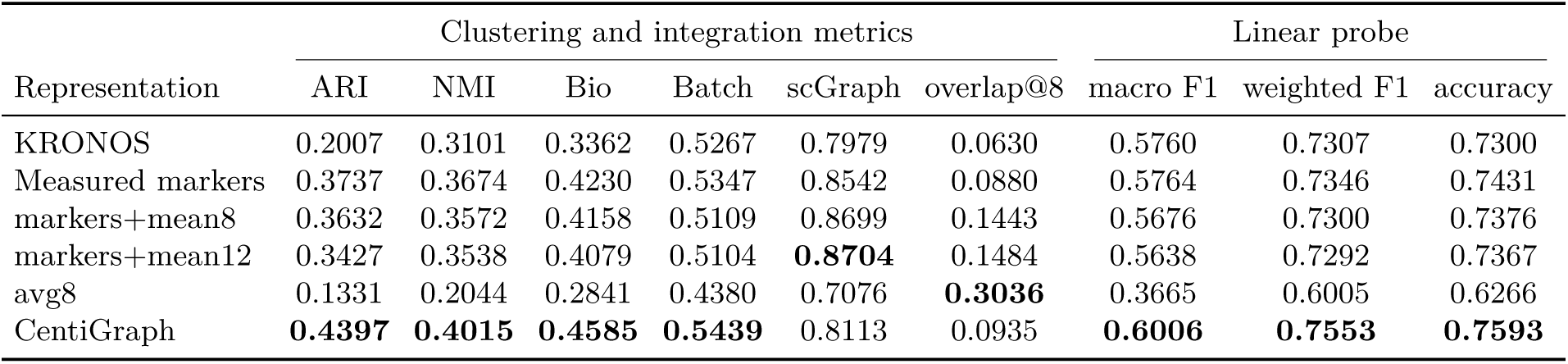
Training-free neighbour controls and linear probe, means over the 9 spora-bench test cohorts (same cells and scorer as Table 1). Controls use the per-image standardised markers **z** on the same 8-nearest-neighbour graph as CentiGraph: markers+mean8 = [**z***_i_,* mean of 8 neighbours], markers+mean12 the same with 12 neighbours, avg8 the mean over the cell and its 8 neighbours. Probe: multinomial logistic regression, patient-grouped cross-validation on test-split cells. Bold marks the highest value per column.

|  | Clustering and integration metrics |  |  |  |  |  | Linear probe |  |  |
| Representation | ARI | NMI | Bio | Batch | scGraph | overlap@8 | macro F1 | weighted F1 | accuracy |
|---|---|---|---|---|---|---|---|---|---|
| KRONOS | 0.2007 | 0.3101 | 0.3362 | 0.5267 | 0.7979 | 0.0630 | 0.5760 | 0.7307 | 0.7300 |
| Measured markers | 0.3737 | 0.3674 | 0.4230 | 0.5347 | 0.8542 | 0.0880 | 0.5764 | 0.7346 | 0.7431 |
| markers+mean8 | 0.3632 | 0.3572 | 0.4158 | 0.5109 | 0.8699 | 0.1443 | 0.5676 | 0.7300 | 0.7376 |
| markers+mean12 | 0.3427 | 0.3538 | 0.4079 | 0.5104 | **0.8704** | 0.1484 | 0.5638 | 0.7292 | 0.7367 |
| avg8 | 0.1331 | 0.2044 | 0.2841 | 0.4380 | 0.7076 | **0.3036** | 0.3665 | 0.6005 | 0.6266 |
| CentiGraph | **0.4397** | **0.4015** | **0.4585** | **0.5439** | 0.8113 | 0.0935 | **0.6006** | **0.7553** | **0.7593** |

The controls carry more spatial information than CentiGraph. Their overlap@8 is higher in all 9 cohorts, with 9-cohort means of 0.1443 (markers+mean8), 0.1484 (markers+mean12) and 0.3036 (avg8), against 0.0935. The concatenation controls also have the highest scGraph (0.8699 and 0.8704, against 0.8542 for the markers and 0.8113 for CentiGraph), and all three controls have the lowest Batch scores (0.4380–0.5109). Relative to these controls, CentiGraph’s embedding stays close to the focal cell’s own profile.

In the linear probe, CentiGraph has the highest 9-cohort mean macro F1 (0.6006), weighted F1 (0.7553) and accuracy (0.7593). The markers reach a macro F1 of 0.5764 and KRONOS 0.5760; the concatenation controls are below the markers (0.5676 and 0.5638) and avg8 is lowest (0.3665). The probe result is less uniform across cohorts than the mean (Table 13). CentiGraph has the highest macro F1 in 5 of 9 cohorts (cords2023cancer, cords2024cancer, danenberg2022breast, hoch2022multiplexed and meyer2025stratification). KRONOS is highest in moldoveanu2022spatially, phillips2021immune and rigamonti2024integrating, and the markers are highest in schulz2024immucan (0.6986 vs 0.6700). CentiGraph exceeds the markers in 7 of 9 cohorts and KRONOS in 5 of 9. The largest margin over the markers is in hoch2022multiplexed (0.7818 vs 0.7063). Under the probe, KRONOS is close to the markers on average although its Bio is much lower (0.3362 vs 0.4230): its 6,912- to 18,816-dimensional embeddings separate cell types linearly better than their clustering metrics indicate. CentiGraph’s embedding has 256 dimensions.

### 4.4 Sensitivity to DINO hyperparameters

We trained seven models of 20,000 steps each (global batch 2,048, 1 H200 GPU per run). Each run changes one value from the default of *K* = 64 prototypes, final teacher temperature 0.07 and EMA base momentum 0.996: *K* ∈ {32, 128}, final teacher temperature ∈ {0.04, 0.10} or EMA base momentum ∈ {0.99, 0.999}. The runs are scored on the same cells as in Section 4.1. Figure 7 shows the results, and Table 10 in the appendix gives all metrics.

**Figure 7:**
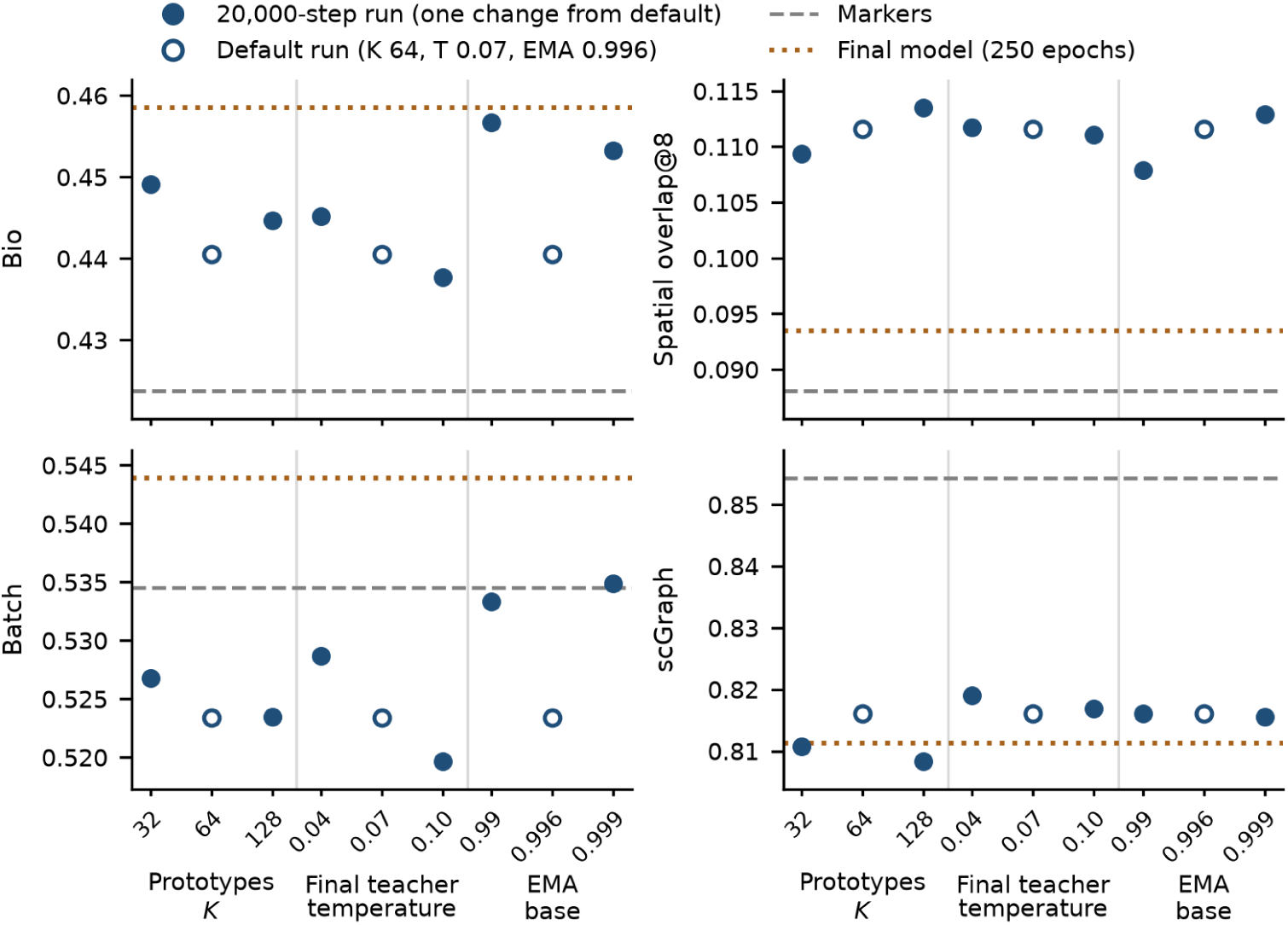
Sensitivity to DINO hyperparameters. Bio, overlap@8, Batch and scGraph (means over the 9 spora-bench cohorts) for 20,000-step runs that each change one hyperparameter from the default (K = 64 prototypes, final teacher temperature 0.07, EMA base 0.996; open circles, repeated in each group). Dashed line: measured markers; dotted line: final 250-epoch model. All seven settings exceed the markers on Bio (0.4377–0.4567 vs 0.4238) and overlap@8 (0.1079–0.1135 vs 0.0881) but are below the markers on scGraph (0.8084–0.8190 vs 0.8543); six of seven are below the markers on Batch. The final 250-epoch model has lower overlap@8 (0.0935) than every 20,000-step run.

All 7 models exceed the markers on Bio (0.4377–0.4567 vs 0.4238 in this evaluation), on ASW (0.5351–0.5359 vs 0.5281) and on overlap@8 (0.1079–0.1135 vs 0.0881). The direction of the Bio and ASW results therefore does not depend on a particular DINO setting. The Batch result is not reproduced: Batch ranges from 0.5197 to 0.5349, and only an EMA base momentum of 0.999 (0.5349) is above the markers (0.5345). No setting reaches the markers on scGraph (0.8084–0.8190 vs 0.8543). The default setting has the second-lowest Bio (0.4405), and the spread of Bio across settings is of the same order as the margin of the default model over the markers, so the sweep does not resolve differences between DINO settings. The small effect of these hyperparameters is consistent with the gradient path of Section 3.4, in which DINO reaches the evaluated embedding only through the shared backbone.

## 5 Discussion

**Summary.** A cell-centric encoder pretrained only on fluorescence data and applied without fitting to 8 IMC cohorts and 1 CODEX cohort gives embeddings that exceed the measured marker intensities on biological conservation (0.4585 vs 0.4230), with a resolution-independent cell-type silhouette that is higher in 8 of 9 cohorts and in all 7 sweep settings. The size of this gain is modest: most of it lies in the clustering metrics, and the silhouette margin is 0.0063. The markers remain higher on scGraph, whose reference is marker expression. Against image-only KRONOS embeddings the gains are large, which mainly reflects that CentiGraph receives the markers as input; measured intensities remain the reference that a learned representation should be tested against, as also reported for KRONOS in cross-cohort cell-type transfer [18].

**What the evaluated embedding contains.** The evaluated embedding is the bottleneck of the masked-reconstruction path and is a function of the focal cell and its up to 8 graph neighbours (Section 3.4). Two observations indicate that the DINO objective contributes little to it: DINO hyperparameters move the 9-cohort Bio only within 0.4377–0.4567, and the 20,000-step models reach Bio similar to the final model. The evaluated model is therefore best described as a neighbour-aware masked-reconstruction encoder, pretrained across cohorts with a shared marker vocabulary, whose backbone is shared with a graph-hop DINO objective. Combining a cell’s profile with its neighbours’ profiles can reduce quantification noise, including signal that segmentation assigns to the wrong cell, and per-sample standardisation can by itself change batch ASW and clustering (Section 3.8). The neighbour controls separate the first of these operations: appending the mean profile of the same 8 neighbours lowers Bio below the focal-cell markers, so the Bio margin is not explained by neighbour aggregation alone (Section 4.3). The linear probe gives the same ordering of means without the label-tuned clustering, but CentiGraph is the best representation in only 5 of 9 cohorts. The difference between per-sample and per-image standardisation is not separated.

**Neighbour information in the cell embedding**. The reconstruction objective hides part of the focal cell’s markers while its neighbours’ markers remain visible, so it rewards predicting the focal cell partly from its niche. Rare cells, cells at compartment boundaries and cells whose phenotype differs from that of their neighbourhood, such as T cells within tumour regions, may therefore be drawn towards their neighbourhood in embedding space. The final model has a lower overlap@8 than every 20,000-step model while its Bio is similar, which is consistent with longer training moving the embedding towards the focal cell’s own profile, and its overlap@8 is lower than that of every neighbour control (Section 4.3). Niche analyses that cluster these embeddings and then relate the clusters to spatial context can be partly circular, and associations between such niches and clinical variables should be interpreted accordingly.

### 5.1 Scope of the evaluation

- **Baselines.** The learned comparator is KRONOS (image input, third-party wrapper with one correction). Training-free neighbour controls are compared; vocabulary-restricted marker baselines and other learned spatial models are not.
- **Metrics and replication.** ARI and NMI use a label-tuned Leiden resolution; labels and the scGraph reference may be marker-derived; patient batches include biological variation. One pretraining seed is reported without confidence intervals.
- **Benchmark composition and tasks.** Eight of the 9 test cohorts are IMC; two have 3 test patients. A linear probe on test-split patients is reported; spora-bench’s train-split probe, label transfer, niche detection and patient-level prediction are not.

## Code and data availability

The code is available at https://github.com/s4n9hyun/CentiGraph, and the model weights (graph model and image encoder), the marker vocabulary and a model card at https://huggingface.co/s4n9hyunlee/CentiGraph, both under the Apache 2.0 licence. The model card states the intended scope of the embeddings: each embedding includes information from the cell’s spatial neighbours; rare or niche-discordant cells may be drawn towards their neighbourhood; niche–clinical association analyses built on the embeddings can be partly circular; and image features are computed from pixel-defined crops whose physical extent depends on the platform. The public pretraining and benchmark data are available from their original sources: NIH-NIAID (CellDive, MxIF and IBEX data), UF CODEX (spleen and thymus, HuBMAP) and the spora and spora-bench cohorts. The benchmark results (per-cohort metrics, linear-probe scores, the list of evaluated cells and the hyperparameter sweep), the per-sample manifest of the pretraining corpus and the figure scripts are deposited at Zenodo (https://doi.org/10.5281/zenodo.25041403, CC BY 4.0).

## Acknowledgements

This research was supported by the “Advanced GPU Utilization Support Program” funded by the Government of the Republic of Korea (Ministry of Science and ICT). The program provided the H200 GPUs used for pretraining and evaluation. We thank the authors of the public datasets and of spora and spora-bench for making their data available.

## A Supplementary information

### A.1 Pretraining corpus by source

Table 3 lists the 18 sources of the pretraining corpus. Marker channels from all sources are mapped to a shared vocabulary of 199 markers after harmonisation of channel names; markers that a source does not measure are set to 0 and flagged by the measurement indicators (Section 3.2).

**Table 3:**
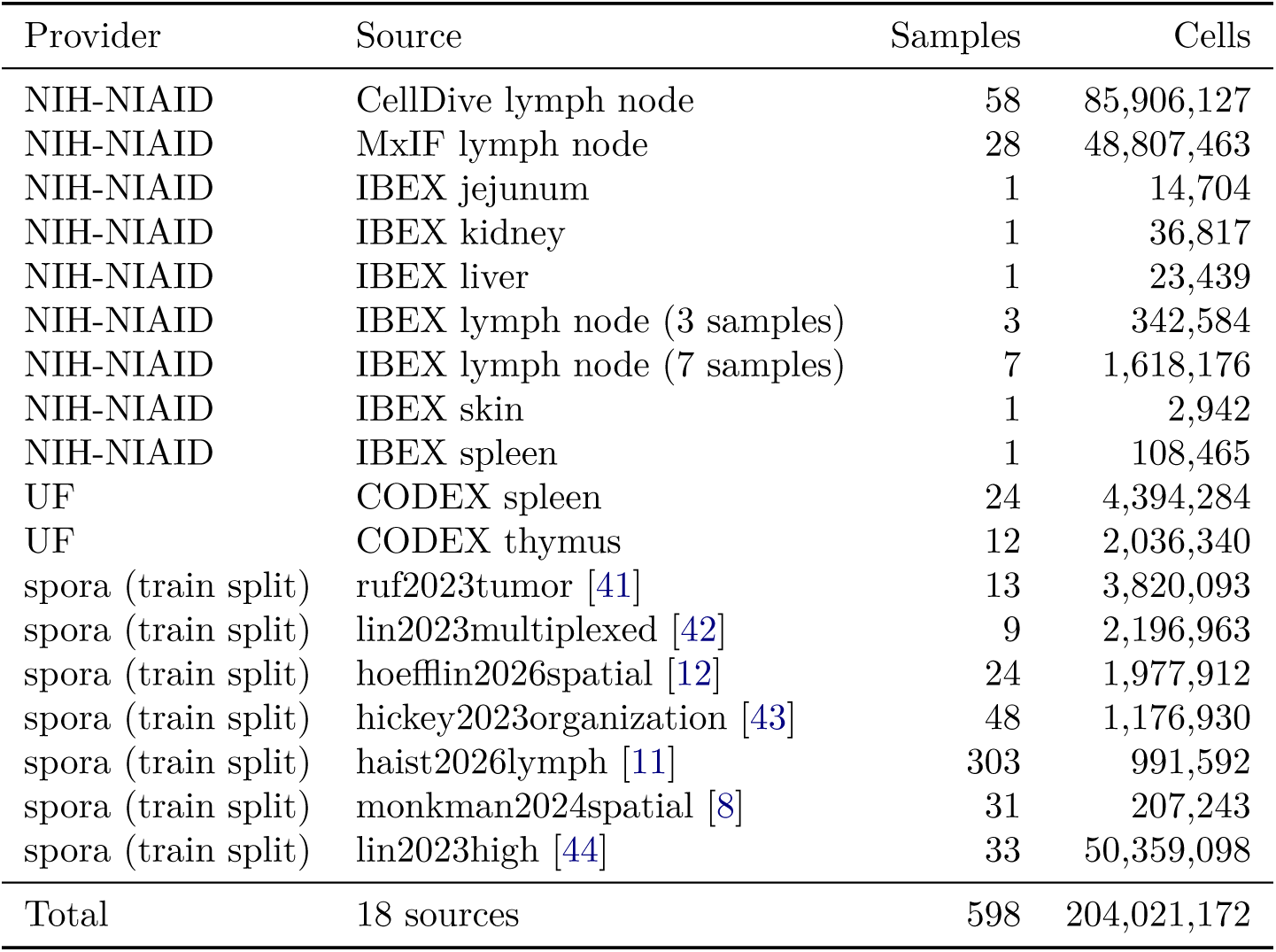
Pretraining corpus by source. All sources are fluorescence platforms; the corpus contains no IMC data, and none of the 9 evaluation cohorts is a source.

### A.2 Global-view size and training details

Figure 2 shows the size of the 4-hop global view on the *k* = 8 cell graph (Section 3.1). Table 4 lists the settings of the final model and of the image encoder.

### A.3 Per-cohort spora-bench results and KRONOS wrapper correction

Tables 5 to 8 give all metrics per cohort for CentiGraph, the corrected KRONOS wrapper, the uncorrected KRONOS wrapper and the measured markers. Table 9 gives the per-cohort relative change of CentiGraph over KRONOS shown in Fig. 6. As 9-cohort means, the relative change over KRONOS is +36.4% on Bio, +119.1% on ARI, +29.5% on NMI, +7.3% on ASW, +3.3% on Batch, +1.7% on scGraph and +48.5% on overlap@8.

**Table 4:**
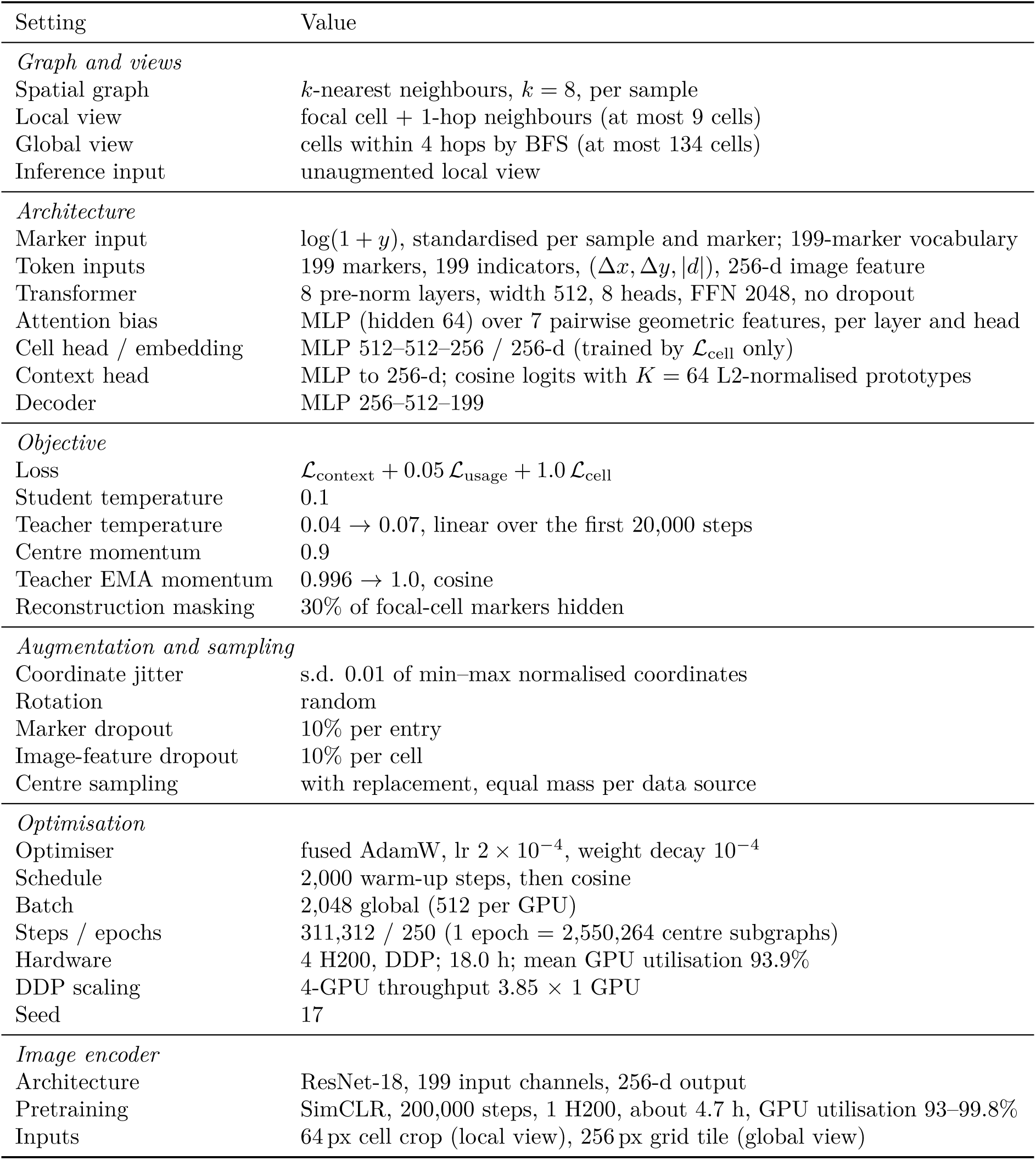
Settings of the final CentiGraph model and of the frozen image encoder.

| Setting | Value |
|---|---|
| *Graph and views* |  |
| Spatial graph | *k*-nearest neighbours, *k* = 8, per sample |
| Local view | focal cell + 1-hop neighbours (at most 9 cells) |
| Global view | cells within 4 hops by BFS (at most 134 cells) |
| Inference input | unaugmented local view |
| *Architecture* |  |
| Marker input | log(1 + *y*), standardised per sample and marker; 199-marker vocabulary |
| Token inputs | 199 markers, 199 indicators, (Δ*x*, Δ*y*, \|*d*\|), 256-d image feature |
| Transformer | 8 pre-norm layers, width 512, 8 heads, FFN 2048, no dropout |
| Attention bias | MLP (hidden 64) over 7 pairwise geometric features, per layer and head |
| Cell head / embedding | MLP 512–512–256 / 256-d (trained by ℒ<sub>cell</sub> only) |
| Context head | MLP to 256-d; cosine logits with *K* = 64 L2-normalised prototypes |
| Decoder | MLP 256–512–199 |
| *Objective* |  |
| Loss | ℒ<sub>context</sub> + 0.05 ℒ<sub>usage</sub> + 1.0 ℒ<sub>cell</sub> |
| Student temperature | 0.1 |
| Teacher temperature | 0.04 → 0.07, linear over the first 20,000 steps |
| Centre momentum | 0.9 |
| Teacher EMA momentum | 0.996 → 1.0, cosine |
| Reconstruction masking | 30% of focal-cell markers hidden |
| *Augmentation and sampling* |  |
| Coordinate jitter | s.d. 0.01 of min–max normalised coordinates |
| Rotation | random |
| Marker dropout | 10% per entry |
| Image-feature dropout | 10% per cell |
| Centre sampling | with replacement, equal mass per data source |
| *Optimisation* |  |
| Optimiser | fused AdamW, lr 2 × 10<sup>-4</sup>, weight decay 10<sup>-4</sup> |
| Schedule | 2,000 warm-up steps, then cosine |
| Batch | 2,048 global (512 per GPU) |
| Steps / epochs | 311,312 / 250 (1 epoch = 2,550,264 centre subgraphs) |
| Hardware | 4 H200, DDP; 18.0 h; mean GPU utilisation 93.9% |
| DDP scaling | 4-GPU throughput 3.85 × 1 GPU |
| Seed | 17 |
| *Image encoder* |  |
| Architecture | ResNet-18, 199 input channels, 256-d output |
| Pretraining | SimCLR, 200,000 steps, 1 H200, about 4.7 h, GPU utilisation 93–99.8% |
| Inputs | 64 px cell crop (local view), 256 px grid tile (global view) |

**Table 5:**
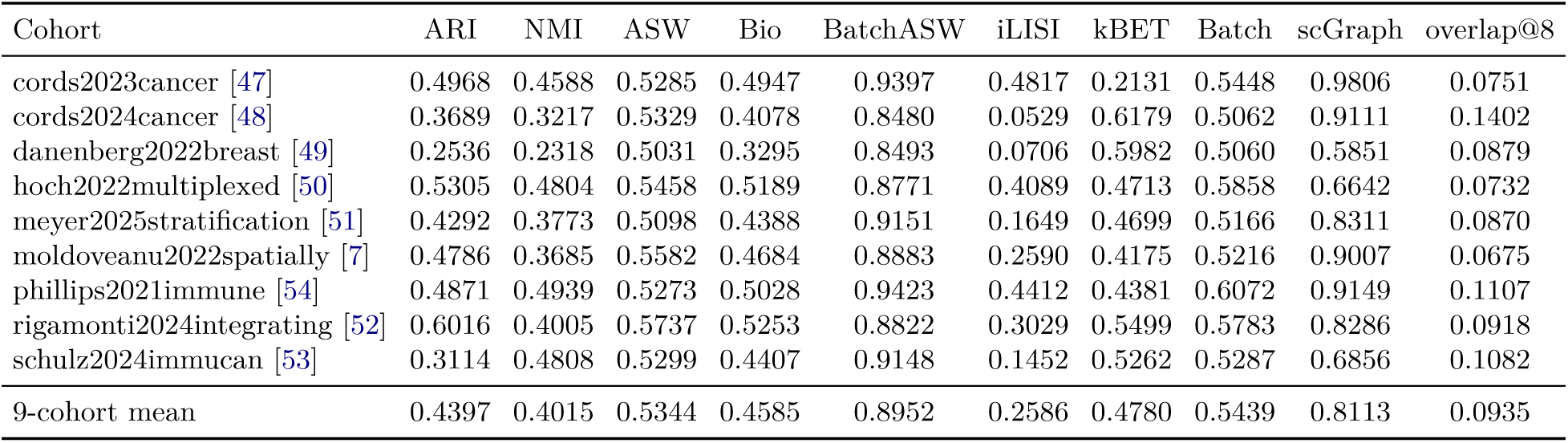
Per-cohort results of CentiGraph (250 epochs, local-view inference) on the spora-bench test splits, with the source study of each cohort.

| Cohort | ARI | NMI | ASW | Bio | BatchASW | iLISI | kBET | Batch | scGraph | overlap@8 |
|---|---|---|---|---|---|---|---|---|---|---|
| cords2023cancer [47] | 0.4968 | 0.4588 | 0.5285 | 0.4947 | 0.9397 | 0.4817 | 0.2131 | 0.5448 | 0.9806 | 0.0751 |
| cords2024cancer [48] | 0.3689 | 0.3217 | 0.5329 | 0.4078 | 0.8480 | 0.0529 | 0.6179 | 0.5062 | 0.9111 | 0.1402 |
| danenberg2022breast [49] | 0.2536 | 0.2318 | 0.5031 | 0.3295 | 0.8493 | 0.0706 | 0.5982 | 0.5060 | 0.5851 | 0.0879 |
| hoch2022multiplexed [50] | 0.5305 | 0.4804 | 0.5458 | 0.5189 | 0.8771 | 0.4089 | 0.4713 | 0.5858 | 0.6642 | 0.0732 |
| meyer2025stratification [51] | 0.4292 | 0.3773 | 0.5098 | 0.4388 | 0.9151 | 0.1649 | 0.4699 | 0.5166 | 0.8311 | 0.0870 |
| moldoveanu2022spatially [7] | 0.4786 | 0.3685 | 0.5582 | 0.4684 | 0.8883 | 0.2590 | 0.4175 | 0.5216 | 0.9007 | 0.0675 |
| phillips2021immune [54] | 0.4871 | 0.4939 | 0.5273 | 0.5028 | 0.9423 | 0.4412 | 0.4381 | 0.6072 | 0.9149 | 0.1107 |
| rigamonti2024integrating [52] | 0.6016 | 0.4005 | 0.5737 | 0.5253 | 0.8822 | 0.3029 | 0.5499 | 0.5783 | 0.8286 | 0.0918 |
| schulz2024immucan [53] | 0.3114 | 0.4808 | 0.5299 | 0.4407 | 0.9148 | 0.1452 | 0.5262 | 0.5287 | 0.6856 | 0.1082 |
| 9-cohort mean | 0.4397 | 0.4015 | 0.5344 | 0.4585 | 0.8952 | 0.2586 | 0.4780 | 0.5439 | 0.8113 | 0.0935 |

**Table 6:** Per-cohort results of KRONOS with the corrected spora-bench wrapper (the KRONOS reference in all comparisons).

| Cohort | ARI | NMI | ASW | Bio | BatchASW | iLISI | kBET | Batch | scGraph | overlap@8 |
|---|---|---|---|---|---|---|---|---|---|---|
| cords2023cancer | 0.2008 | 0.2934 | 0.5128 | 0.3357 | 0.9217 | 0.5096 | 0.2628 | 0.5647 | 0.9913 | 0.0483 |
| cords2024cancer | 0.0751 | 0.1940 | 0.4966 | 0.2552 | 0.7718 | 0.0524 | 0.6337 | 0.4860 | 0.7324 | 0.0980 |
| danenberg2022breast | 0.0739 | 0.1784 | 0.4803 | 0.2442 | 0.7973 | 0.0693 | 0.5899 | 0.4855 | 0.7322 | 0.0611 |
| hoch2022multiplexed | 0.1357 | 0.3072 | 0.5091 | 0.3173 | 0.9116 | 0.4390 | 0.4327 | 0.5944 | 0.6099 | 0.0566 |
| meyer2025stratification | 0.0632 | 0.2734 | 0.4665 | 0.2677 | 0.8009 | 0.1581 | 0.5581 | 0.5057 | 0.8315 | 0.0555 |
| moldoveanu2022spatially | 0.1080 | 0.3358 | 0.5205 | 0.3214 | 0.9136 | 0.1339 | 0.2818 | 0.4431 | 0.8295 | 0.0518 |
| phillips2021immune | 0.4086 | 0.4331 | 0.4889 | 0.4435 | 0.9058 | 0.3854 | 0.4748 | 0.5887 | 0.8797 | 0.0714 |
| rigamonti2024integrating | 0.6420 | 0.3943 | 0.5296 | 0.5220 | 0.8690 | 0.2246 | 0.5830 | 0.5589 | 0.7709 | 0.0621 |
| schulz2024immucan | 0.0985 | 0.3813 | 0.4768 | 0.3189 | 0.8471 | 0.1356 | 0.5576 | 0.5134 | 0.8034 | 0.0618 |
| 9-cohort mean | 0.2007 | 0.3101 | 0.4979 | 0.3362 | 0.8599 | 0.2342 | 0.4861 | 0.5267 | 0.7979 | 0.0630 |

spora-bench’s KRONOS wrapper applies a background-masking step to each cell’s input. In the uncorrected wrapper this step overwrote the source image in place, so the inputs of all later cells from the same image were computed from an already masked image. The corrected wrapper masks a copy of the image. The correction raises the KRONOS scores in every cohort (Fig. 3 in Section 3.8). The 9-cohort means of the uncorrected wrapper are Bio 0.2276, Batch 0.4288, scGraph 0.7483 and overlap@8 0.0436, against 0.3362, 0.5267, 0.7979 and 0.0630 for the corrected wrapper. All comparisons in the main text use the corrected wrapper.

### A.4 Hyperparameter sweep

Table 10 gives all metrics of the 20,000-step sweep (Section 4.4), as means over the 9 spora-bench cohorts on the same evaluated cells as the main benchmark. The marker row is the marker reference as scored in the sweep evaluation.

**Table 7:** Per-cohort results of KRONOS with the uncorrected spora-bench wrapper (reported for reference only).

| Cohort | ARI | NMI | ASW | Bio | BatchASW | iLISI | kBET | Batch | scGraph | overlap@8 |
|---|---|---|---|---|---|---|---|---|---|---|
| cords2023cancer | 0.1000 | 0.1551 | 0.5037 | 0.2529 | 0.9086 | 0.6270 | 0.4306 | 0.6554 | 0.9567 | 0.0352 |
| cords2024cancer | 0.0317 | 0.0526 | 0.4704 | 0.1849 | 0.4671 | 0.0602 | 0.4231 | 0.3168 | 0.7053 | 0.0812 |
| danenberg2022breast | 0.0512 | 0.0620 | 0.4469 | 0.1867 | 0.4845 | 0.0823 | 0.3733 | 0.3134 | 0.6419 | 0.0453 |
| hoch2022multiplexed | 0.0736 | 0.1998 | 0.4759 | 0.2497 | 0.8257 | 0.3546 | 0.2678 | 0.4827 | 0.6160 | 0.0367 |
| meyer2025stratification | 0.0489 | 0.0781 | 0.4233 | 0.1835 | 0.5666 | 0.2106 | 0.2588 | 0.3453 | 0.8221 | 0.0353 |
| moldoveanu2022spatially | 0.0568 | 0.2076 | 0.4950 | 0.2531 | 0.7691 | 0.1739 | 0.0715 | 0.3382 | 0.8602 | 0.0369 |
| phillips2021immune | 0.1244 | 0.2775 | 0.3669 | 0.2563 | 0.8753 | 0.1777 | 0.1039 | 0.3856 | 0.7015 | 0.0359 |
| rigamonti2024integrating | 0.0372 | 0.1937 | 0.5109 | 0.2473 | 0.8069 | 0.3004 | 0.7296 | 0.6123 | 0.6854 | 0.0493 |
| schulz2024immucan | 0.0801 | 0.1742 | 0.4487 | 0.2343 | 0.6084 | 0.2106 | 0.4092 | 0.4094 | 0.7458 | 0.0366 |
| 9-cohort mean | 0.0671 | 0.1556 | 0.4602 | 0.2276 | 0.7014 | 0.2441 | 0.3409 | 0.4288 | 0.7483 | 0.0436 |

**Table 8:**
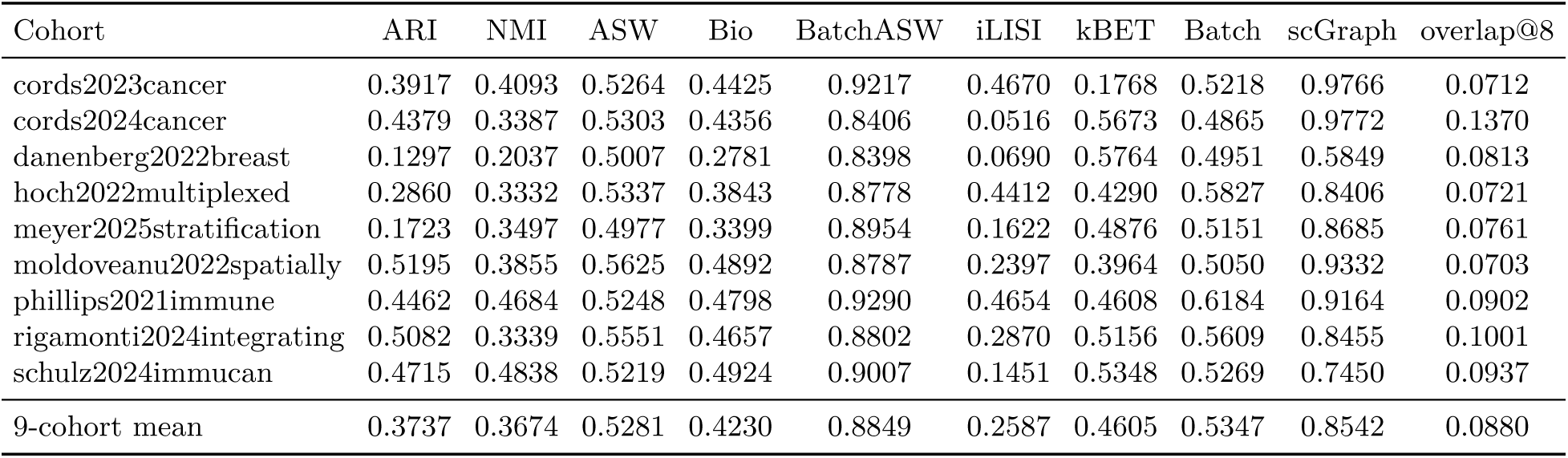
Per-cohort results of the measured log marker intensities.

**Table 9:** Per-cohort relative change of CentiGraph over KRONOS (corrected wrapper), CentiGraph / KRONOS − 1. cords2023cancer and phillips2021immune have 3 test patients; their Batch values are unreliable.

| Cohort | Bio | ARI | NMI | ASW | Batch | scGraph | overlap@8 |
|---|---|---|---|---|---|---|---|
| cords2023cancer | +47.4% | +147.4% | +56.4% | +3.0% | −3.5% | −1.1% | +55.3% |
| cords2024cancer | +59.8% | +391.0% | +65.9% | +7.3% | +4.2% | +24.4% | +43.1% |
| danenberg2022breast | +34.9% | +243.3% | +29.9% | +4.7% | +4.2% | −20.1% | +43.8% |
| hoch2022multiplexed | +63.5% | +290.8% | +56.4% | +7.2% | −1.5% | +8.9% | +29.3% |
| meyer2025stratification | +63.9% | +578.9% | +38.0% | +9.3% | +2.2% | −0.0% | +56.7% |
| moldoveanu2022spatially | +45.7% | +343.1% | +9.8% | +7.2% | +17.7% | +8.6% | +30.3% |
| phillips2021immune | +13.4% | +19.2% | +14.1% | +7.9% | +3.1% | +4.0% | +55.1% |
| rigamonti2024integrating | +0.6% | −6.3% | +1.6% | +8.3% | +3.5% | +7.5% | +47.9% |
| schulz2024immucan | +38.2% | +216.0% | +26.1% | +11.2% | +3.0% | −14.7% | +75.1% |

**Table 10:** DINO hyperparameter sweep: 20,000-step runs, each changing one value from the default (K64_T007_E0996: *K* = 64 prototypes, final teacher temperature 0.07, EMA base 0.996). EMA099/EMA0999: EMA base 0.99/0.999; K32/K128: 32/128 prototypes; T004/T010: final teacher temperature 0.04/0.10. Means over the 9 spora-bench cohorts; one run per setting.

| Setting | ARI | NMI | ASW | Bio | BatchASW | iLISI | kBET | Batch | scGraph | overlap@8 |
|---|---|---|---|---|---|---|---|---|---|---|
| EMA099 | 0.4322 | 0.4023 | 0.5357 | 0.4567 | 0.8912 | 0.2482 | 0.4606 | 0.5333 | 0.8161 | 0.1079 |
| EMA0999 | 0.4293 | 0.3950 | 0.5357 | 0.4533 | 0.8945 | 0.2460 | 0.4642 | 0.5349 | 0.8155 | 0.1129 |
| K128 | 0.4073 | 0.3909 | 0.5359 | 0.4447 | 0.8932 | 0.2430 | 0.4343 | 0.5235 | 0.8084 | 0.1135 |
| K32 | 0.4182 | 0.3940 | 0.5351 | 0.4491 | 0.8919 | 0.2477 | 0.4408 | 0.5268 | 0.8108 | 0.1094 |
| K64_T007_E0996 (default) | 0.4014 | 0.3847 | 0.5352 | 0.4405 | 0.8926 | 0.2410 | 0.4367 | 0.5234 | 0.8161 | 0.1116 |
| T004 | 0.4113 | 0.3890 | 0.5352 | 0.4452 | 0.8929 | 0.2433 | 0.4500 | 0.5287 | 0.8190 | 0.1117 |
| T010 | 0.3830 | 0.3952 | 0.5351 | 0.4377 | 0.8921 | 0.2419 | 0.4252 | 0.5197 | 0.8169 | 0.1111 |
| Measured markers | 0.3746 | 0.3687 | 0.5281 | 0.4238 | 0.8849 | 0.2586 | 0.4601 | 0.5345 | 0.8543 | 0.0881 |

### A.5 Neighbour controls and linear probe per cohort

**Table 11:** Per-cohort Bio of the training-free neighbour controls and the main representations (spora-bench test split). Bold marks the highest value per cohort.

| Cohort | KRONOS | Markers | markers+mean8 | markers+mean12 | avg8 | CentiGraph |
|---|---|---|---|---|---|---|
| cords2023cancer | 0.3357 | 0.4425 | 0.4313 | 0.3815 | 0.2950 | **0.4947** |
| cords2024cancer | 0.2552 | **0.4356** | 0.4196 | 0.4138 | 0.2566 | 0.4078 |
| danenberg2022breast | 0.2442 | 0.2781 | 0.3095 | 0.2940 | 0.2357 | **0.3295** |
| hoch2022multiplexed | 0.3173 | 0.3843 | 0.3395 | 0.3584 | 0.2842 | **0.5189** |
| meyer2025stratification | 0.2677 | 0.3399 | 0.4266 | 0.4334 | 0.2303 | **0.4388** |
| moldoveanu2022spatially | 0.3214 | **0.4892** | 0.4105 | 0.4095 | 0.3072 | 0.4684 |
| phillips2021immune | 0.4435 | 0.4798 | 0.4674 | 0.4723 | 0.3364 | **0.5028** |
| rigamonti2024integrating | 0.5220 | 0.4657 | 0.4819 | 0.4562 | 0.3466 | **0.5253** |
| schulz2024immucan | 0.3189 | **0.4924** | 0.4559 | 0.4521 | 0.2651 | 0.4407 |

**Table 12:**
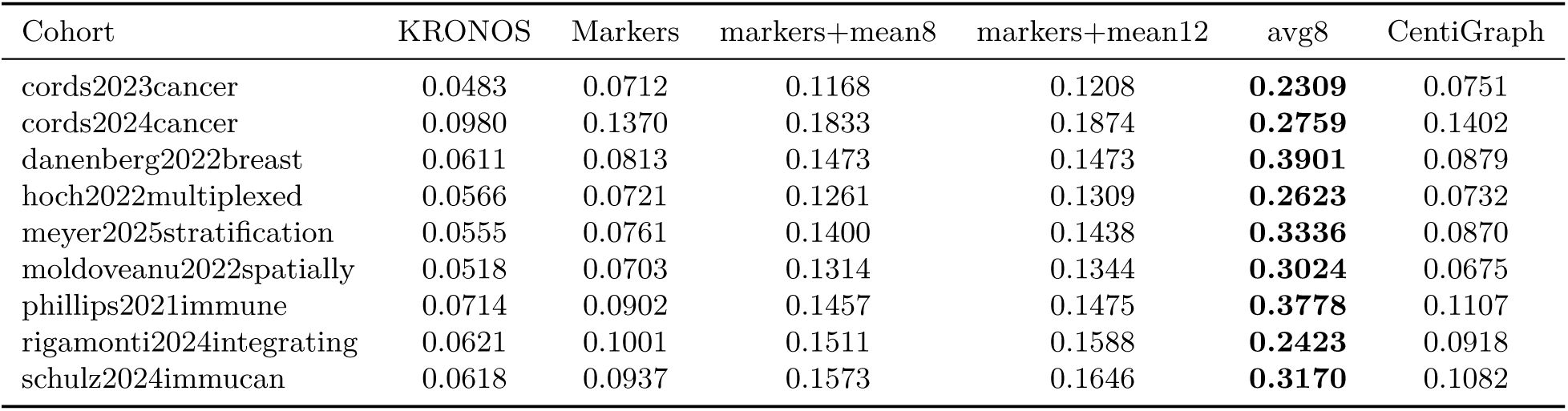
Per-cohort overlap@8 of the training-free neighbour controls and the main representations. Bold marks the highest value per cohort.

**Table 13:** Per-cohort macro F1 of the linear cell-type probe (patient-grouped cross-validation on test-split cells; 3 folds for the cohorts with 3 test patients, otherwise 5). Bold marks the highest value per cohort.

| Cohort | KRONOS | Markers | markers+mean8 | markers+mean12 | avg8 | CentiGraph | Patients |
|---|---|---|---|---|---|---|---|
| cords2023cancer | 0.6388 | 0.6767 | 0.6634 | 0.6596 | 0.5110 | **0.6847** | 3 |
| cords2024cancer | 0.5976 | 0.6767 | 0.6780 | 0.6783 | 0.4806 | **0.7125** | 209 |
| danenberg2022breast | 0.4037 | 0.3796 | 0.3851 | 0.3859 | 0.2747 | **0.4157** | 142 |
| hoch2022multiplexed | 0.6751 | 0.7063 | 0.6920 | 0.6962 | 0.4540 | **0.7818** | 7 |
| meyer2025stratification | 0.5772 | 0.5352 | 0.5426 | 0.5424 | 0.3073 | **0.5893** | 43 |
| moldoveanu2022spatially | **0.5575** | 0.5086 | 0.4922 | 0.4919 | 0.2681 | 0.5322 | 16 |
| phillips2021immune | **0.5111** | 0.4915 | 0.4753 | 0.4475 | 0.2741 | 0.4861 | 3 |
| rigamonti2024integrating | **0.5487** | 0.5141 | 0.5040 | 0.5008 | 0.3482 | 0.5334 | 15 |
| schulz2024immucan | 0.6738 | **0.6986** | 0.6759 | 0.6715 | 0.3809 | 0.6700 | 36 |

## Notes

https://github.com/s4n9hyun/CentiGraph

https://huggingface.co/s4n9hyunlee/CentiGraph

https://doi.org/10.5281/zenodo.25041403

### Competing Interest Statement

The authors have declared no competing interest.

